# Epigenetic heterogeneity sown in embryogenesis can seed cancer decades later

**DOI:** 10.64898/2026.12.04.771335

**Authors:** Lori D. Kregar, Joe Lee, Nick Williams, Michael Spencer Chapman, Emily Mitchell, Oleksii Nikolaienko, Andrew Lawson, Kevin Dawson, Martin Pollard, Karim Mane, Michael A. Quail, Matt Mayho, Nicole Muller-Sienerth, Liv Beathe Gansmo, Per Eystein Lonning, Inigo Martincorena, Elisa Laurenti, Lucy Yates, Stian Knappskog, Jyoti Nangalia, Peter J. Campbell

**Author notes:** Joint corresponding authors, Addresses for correspondence: **Dr Peter J. Campbell** and **Dr Jyoti Nangalia**, Cancer, Ageing & Somatic Mutation Programme, Wellcome Sanger Institute, Hinxton CB10 1SA, United Kingdom.;, **Dr Stian Knappskog**, K.G.Jebsen Center for Epimutations in Cancer, Department of Clinical Science, University of Bergen, Bergen, Norway. Joint first authors (Lori D. Kregar, Joe Lee).

## Abstract

In complex organisms, information on lineage commitment, cell type and history is transmitted from mother to daughter cell through the epigenome, including methylation of DNA. Most studies of CpG methylation in humans have assayed polyclonal tissue samples, obscuring cell-to-cell heterogeneity. We sequenced whole genome and methylome from 695 single-cell-derived colonies of blood cells across 6 individuals: 3 healthy controls and 3 women with breast cancer caused by *BRCA1* promoter methylation. We developed an algorithm, Memento, to assign clonally acquired methylation changes to branches of the phylogenetic tree inferred from somatic mutations. We found that there is a short-lived period in early embryogenesis, starting before gastrulation but after X chromosome inactivation, during which extensive cell-to-cell heterogeneity in DNA methylation is laid down at >70,000 regions genome-wide. Each embryonic cell’s unique pattern of methylation at these regions is then faithfully transmitted to descendant cells for the rest of life, with those descendants distributing across germ layers and organs. Regions carrying this embryonic heterogeneity, described as ‘partially methylated regions’ in studies of bulk tissue, reveal 8 distinctive patterns of allele-specific methylation when studied at clonal resolution, varying by average methylation levels and spatial autocorrelation of methylation states. These regions are conserved across different individuals, are enriched for repressive chromatin marks linked to polycomb-mediated gene silencing and can cause allele-specific transcriptional effects. In the three women with breast cancer, *BRCA1* promoter methylation was acquired in a single embryonic cell before gastrulation. The breast cancers each descended from that specific embryonic cell; had lost the unmethylated copy of *BRCA1*; and showed the hallmark mutational signatures of BRCA1 deficiency. Thus, there is a short-lived period of embryogenesis, before gastrulation, when each embryonic cell establishes its own distinctive profile of DNA methylation at tens of thousands of regions genome-wide that can instigate disease decades later.

## Introduction

Of all the epigenetic marks found in mammalian cells, methylation of cytosines at CpG dinucleotides is the most stable, maintained by a pathway that faithfully copies DNA methylation from template to nascent strand during replication^1^. This means that DNA methylation is likely to be the major encoder of long-term epigenetic memory, with this code interpreted by a series of methylation-sensitive transcription factors that modulate gene transcription^2^ and methyl-CpG-binding proteins that recruit histone modifiers^3^, shaping the wider chromatin landscape.

During mammalian development, the early embryo systematically erases the methylation marks carried by the conceiving spermatozoon and oocyte, replacing them with the methylation blueprint for the new individual^1,4–6^. As development proceeds, methylation levels drop, reaching their nadir at the blastocyst stage^7–9^, before methylation is gradually re-established during progressive lineage specification. Studies across organs within an individual have systematically catalogued cell type-specific methylation profiles^10–13^ – these profiles establish cellular identity and lineage-defining transcriptomic programmes underpinning functional differentiation. Although such analyses of bulk tissues obscure cell-to-cell variation within the sample, regions with heterogeneous methylation have been described^12,14–16^, known as ‘partially methylated domains’. Possible routes to partial methylation include cell-to-cell heterogeneity, active methylation turnover^17^, incomplete methylation maintenance^18,19^, age- or disease-associated drift in methylation^20–23^, and allele-specific changes (such as imprinting or X chromosome inactivation)^24^.

We have previously shown that ancestral lineage trees can be reconstructed from single-cell-derived colonies, organoids or tissue microdissections using spontaneous somatic mutations acquired throughout life^25^ – these phylogenetic trees have sufficient resolution to recapture cell divisions throughout life, right back to early embryogenesis^26–32^. We hypothesised that layering whole genome DNA methylation profiles from single-cell-derived colonies onto their phylogenetic trees would enable us to capture clone-specific variability in methylation acquired during embryonic development.

### Memento: identification of methylation changes at clone-specific resolution

We applied enzymatic methylation sequencing coupled with whole genome sequencing to single-cell-derived haematopoietic colonies from 3 normal donors and 3 donors with breast cancer associated with *BRCA1* promoter methylation (**Figure 1a**; **Table S1**). The source of haematopoietic stem/progenitor cells (HSPCs) was cord blood for one normal donor, bone marrow for the other two normal donors (aged 29 and 77) as well as peripheral blood and spleen for the 77-year-old woman, and peripheral blood for the 3 breast cancer patients (aged 32, 59 and 73). The final dataset comprises genome plus methylome data from 695 colonies (range 80-252/donor). In two normal donors, we also acquired single-cell RNA-sequencing data (scRNA) from 57 and 73 colonies respectively. From each colony, somatic mutations were called and phylogenetic trees reconstructed^33^.

**Figure 1.**
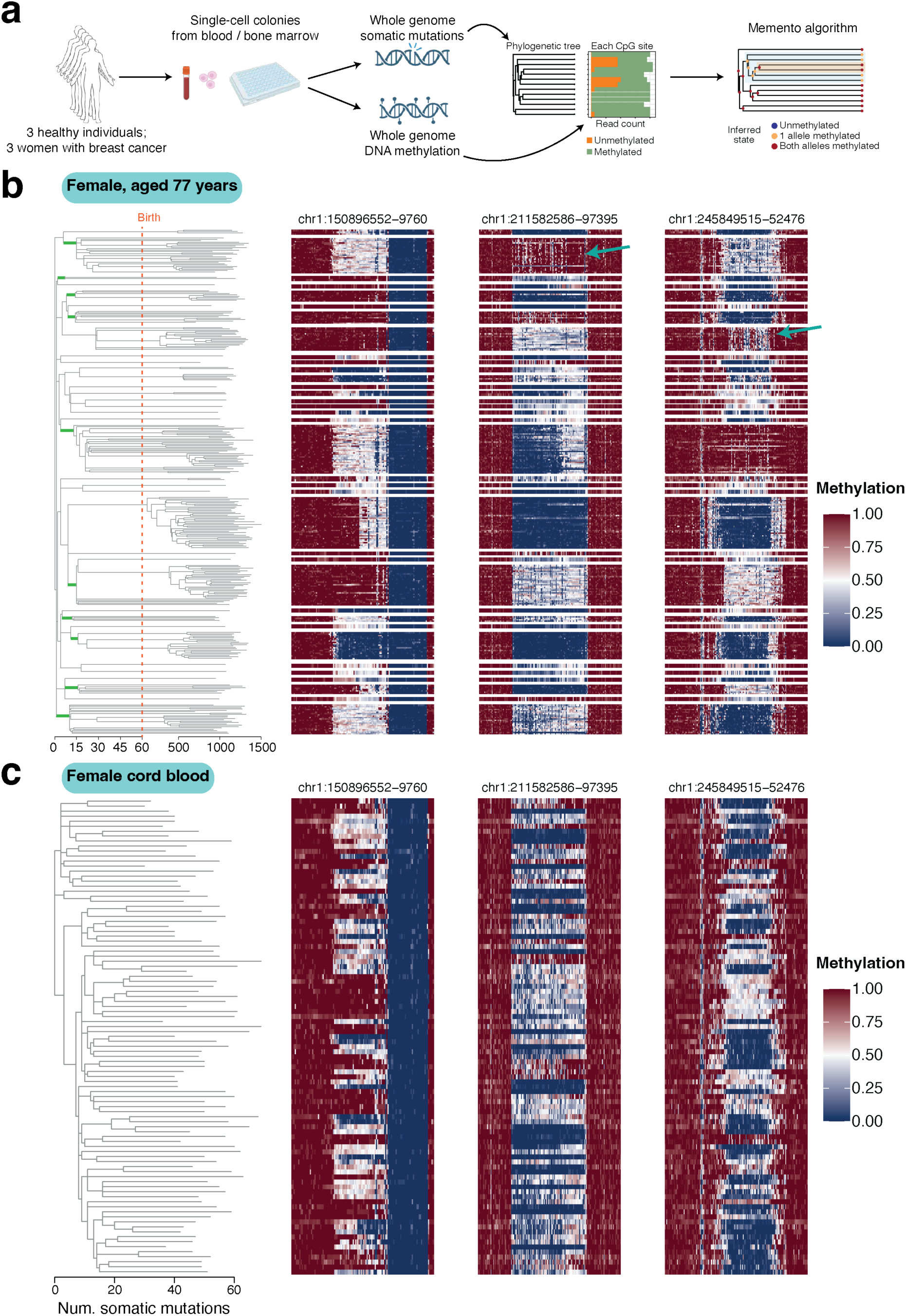
Clone-specific resolution of methylation changes. **(a)** The dataset comprised single-cell-derived colonies grown from 6 donors, with DNA from each colony undergoing whole genome and whole methylome sequencing. An expectation-maximisation algorithm, Memento, was developed to assign methylation changes to one or more branches of the phylogenetic tree built from somatic mutations. **(b,c)** Phylogenetic trees (left) alongside heatmaps showing colony-specific methylation profiles for three regions from chromosome 1 across two donors (a 77-year-old woman, **b**, and a female neonate, **c**). The phylogenetic tree shows the clonal relationships of each single-cell-derived colony, with branch lengths denoting the number of somatic mutations shared by all descendants of that lineage. For the adult (**b**), the axis for the first 60 mutations of molecular time has been stretched to enable visualisation of clonal structure generated during foetal development. Green branches indicate embryonic ancestral lineages at which distinct methylation profiles across the three regions were established. Each tip of the phylogenetic tree represents an individual colony, and these are in line with each row of the heatmap. Each column of the heatmap represents a CpG within the region, in genomic order along the horizontal axis, with the colour of each cell of the heatmaps showing the observed fraction of methylated reads at that CpG in that colony. Arrows indicate clades where a barcode-like pattern of methylation is conserved across all descendants. Num., number; chr, chromosome.

We developed an expectation-maximisation algorithm, ‘Memento’, to assign changes in methylation to specific branches of the phylogenetic tree (**Extended Figure 1a**). Proceeding for each CpG dinucleotide in the genome, the input to the algorithm is the number of reads reporting methylated and unmethylated cytosines, colony by colony. Memento infers which starting (zygote) methylation state, branch changes and error profiles maximise the likelihood of the observed sequencing data, given the known clonal relationships of the colonies. It can identify multiple changes in methylation across the tree, including changes on independent branches and reversions of earlier methylation changes in subclones (**Extended Figure 1b**). Memento can be run in two-state mode for sex chromosomes in males; three-state mode for diploid chromosomes; and four-state mode for reads phased to heterozygous germline polymorphisms (**Extended Figure 2**).

In a companion paper^34^, we use these and other data to describe the general properties of methylation changes across the lifespan, including rates, methylation clocks of ageing^20,21^ and changes associated with somatic driver mutations in DNA methylation genes. In this paper, we focus on regionally clustered changes in methylation acquired during early development.

### Clustered methylation changes acquired during early development

Many of the changes in methylation observed were assigned to branches near the root of the phylogenetic tree – branches that were completed before that lineage had acquired 40 somatic mutations. Given that blood cells have an average of 50-60 mutations at birth^27,35^ and this pattern was observed in the cord blood sample, they must have occurred *in utero*. Neighbouring CpG dinucleotides in the genome often had the same methylation change assigned to the same branch, suggesting that regional effects were operative.

Investigating methylation patterns within and across donors revealed several consistent properties of these regions with clustered changes acquired *in utero* (**Figure 1b,c**; **Extended Figure 3**). First, for each region, there was considerable heterogeneity in the methylation pattern *between* embryonic clades from a single donor – these patterns could include fully unmethylated, fully methylated, fully heterozygous methylation or an uneven, patchy methylation pattern resembling barcodes (arrows in **Figure 1b**). Second, *within* a given embryonic clade, there was striking homogeneity of the methylation pattern, suggesting that, once laid down, these barcodes are stably inherited by that lineage for decades afterwards. Third, sites of the genome with extensive heterogeneity often exhibited the same variability across different donors, suggesting a universality to the genomic regions where this process is active. Fourth, contiguous stretches of the genome showing 50% methylation (white regions in **Figure 1b,c**) tended to phase so that one parental haplotype was fully methylated and the other fully unmethylated (**Extended Figure 4**) – that is, the methylation was heterozygous and phased.

### Covarying methylation changes at tens of thousands of regions genome-wide

To define criteria for formally identifying grouped stretches of the same methylation change, we applied a distance-dependent Chinese Restaurant Process model^36^ to a subset of the data. This found that statistically definable clusters carried ≥4 changes of the same type within 10 contiguous CpGs, from which we developed a heuristic algorithm for the whole dataset. The output is a set of local genomic segments in which there are many concordant methylation changes assigned to the same branch, identified across all branches from all donors – for the following analyses, we term these ‘covarying regions’.

We rescaled the phylogenetic tree so that branch lengths depicted number of covarying regions assigned to that branch, rather than number of somatic mutations (**Figure 2a**; **Extended Figure 5**). The resulting tree has a striking topology. At the branches closest to the root of the tree, fewer than 50-100 covarying regions are assigned per branch, suggesting minimal heritable variation is acquired in the first few cell divisions of embryonic development. After these first few generations, there is then a period of striking epigenetic plasticity, with many branches having several thousands of covarying regions assigned to them. This phase only lasts a few cell divisions – as we descend any given lineage from root to tip, only 1-3 consecutive generations exhibit this accelerated change, and those branches are completed well before 50 somatic mutations have been acquired. Thereafter, the rate of acquisition of clustered methylation change decreases substantially, and is broadly constant across clades. This suggests that there is a discrete, short-lived phase of embryogenesis in which massive, regionally clustered heterogeneity in DNA methylation is established – rates of clustered methylation change before and after this phase are considerably lower.

**Figure 2.**
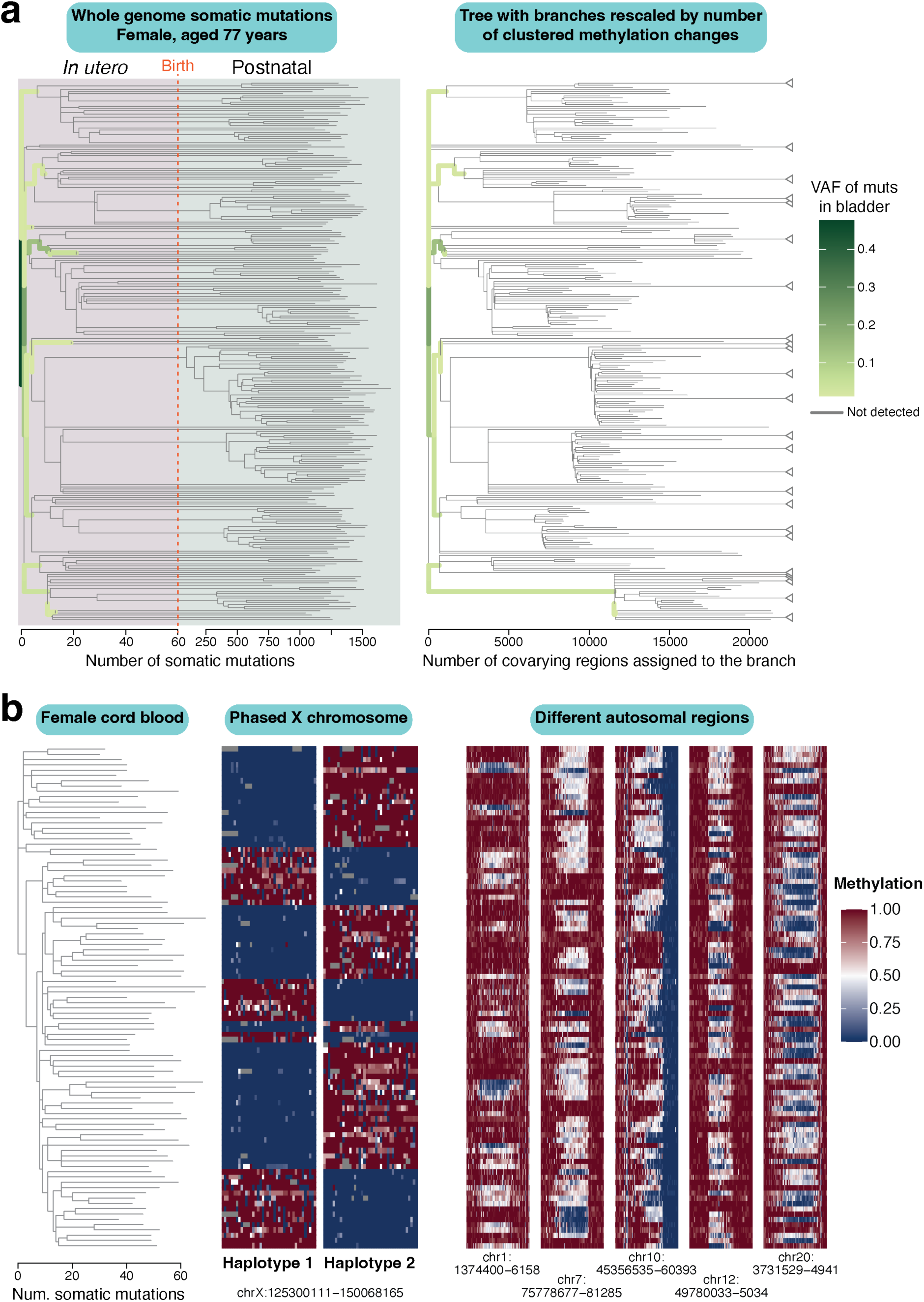
Timing of sweeping methylation changes acquired during embryonic development. **(a)** The left panel shows the phylogenetic tree for the 77-year-old woman with branch lengths scaled by the number of somatic mutations, noting that the axis for the first 60 mutations of molecular time has been stretched to enable visualisation of clonal structure generated during foetal development. The tree on the right has the same branching structure, but branch lengths depict the number of separate regions with clustered methylation changes assigned to that lineage. This tree has had several branches truncated at 22,000 changes (triangles). The colouring of branches depicts the average variant allele fraction (VAF) of mutations assigned to that branch in sequencing data on bladder epithelium from the same woman. **(b)** Phylogenetic tree (left) alongside heatmaps showing colony-specific methylation profiles for a female neonate across one region from chromosome X and five autosomal regions. The donor has a heterozygous SNP within the chromosome X region, enabling methylation data to be phased to the two parental haplotypes, defining which parental copy has undergone X inactivation. Num., number; chr, chromosome.

### Accelerated methylation change begins after X inactivation and before gastrulation

In females, each cell random chooses which parental copy of the X chromosome to inactivate at about the 8 to 64-cell stage of development^37^. Examining CpG islands on the X chromosome phased to heterozygous germline polymorphisms allowed us to time when X inactivation occurred on our phylogenetic trees (**Figure 2b**; **Extended Figure 6**). These showed large blocks of consistent methylation with few transitions between the two parental chromosomes, consistent with X inactivation occurring within the published time window of 8-64 cells. The covarying regions from autosomes showed much more frequent transitions – within any given clade defined by the same choice of inactive X, there were often 3-5 or more subclades with different methylation profiles for these covarying regions.

For one of the research autopsy donors, we had previously sequenced bladder epithelium isolated by laser-capture microdissection^38^. Bladder epithelium is endoderm-derived, whereas blood cells are mesoderm-derived. Therefore, any branches of the phylogenetic tree derived from blood cells that share mutations with bladder epithelium must represent ancestral cells predating gastrulation, when germ layers are specified. We calculated the variant allele fraction in the aggregated bladder data for mutations on each branch of the blood tree (**Figure 2a**). As expected, the allele fraction decreases with distance from the root, but importantly some of the branches with thousands of covarying regions assigned have mutations detectable in the bladder, therefore predating gastrulation.

Thus, we can date the period of accelerated methylation change during human embryogenesis as starting between the landmark events of X inactivation, when the embryo is a blastocyst, and gastrulation, in the third week post-fertilisation.

### Patterns of heterogeneous methylation acquired in early embryogenesis

In total, examining branches that terminated before 40 mutations of molecular time, and were thus restricted to early embryogenesis, we found 74,873 separate genomic regions across the normal donors (**Table S2**). We explored the patterns of methylation change acquired at these regions and their properties.

By eye, the patterns of methylation acquired in early embryogenesis differed from region to region (**Figures 1-2**). To formally measure this, we inferred methylation states across each covarying region for embryonic branches from Memento output. Using the distance between distributions^39^ of mean methylation levels and spatial autocorrelation of state changes across regions, we applied hierarchical clustering to define the broad patterns of heterogeneity observed (**Extended Figure 7**). This identified 8 major patterns of methylation established during the phase of accelerated epigenetic change in early embryogenesis (**Figure 3a**; **Extended Figure 8**).

**Figure 3.**
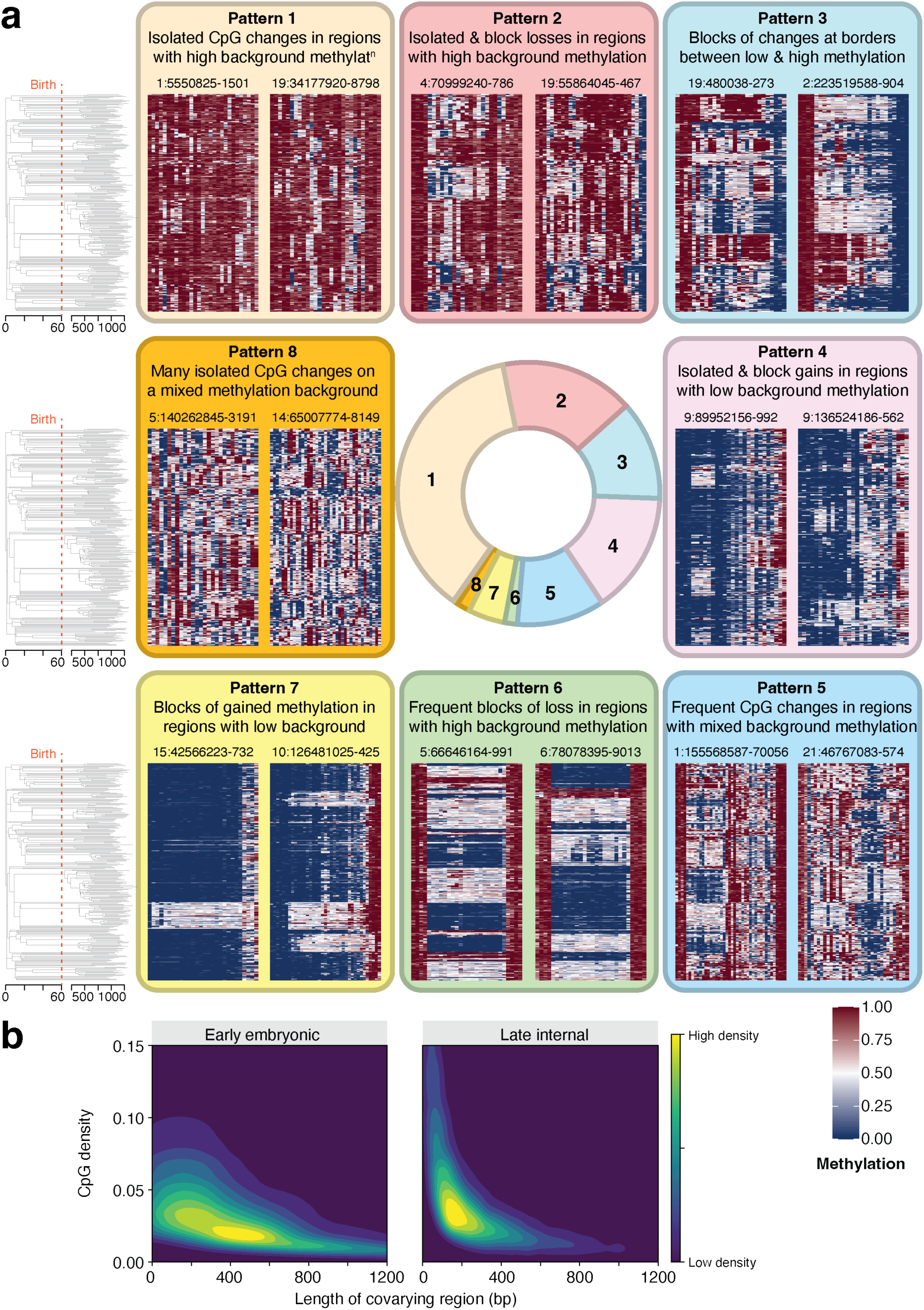
Distinct local profiles of methylation changes acquired during embryonic development. **(a)** Hierarchical clustering of 3,129 genomic regions containing 25-50 CpGs by average methylation levels and frequency of methylation state changes revealed 8 major clusters. The relative frequency of the clusters is shown in the pie chart in the centre. Representative examples for each pattern are distributed around the outside, showing heatmaps of colony-specific methylation for the 77-year-old female donor. Each row of the heatmap denotes the methylation state across the genomic region for a given colony, lined up with the tip of the phylogenetic tree representing that colony on the left of the figure. **(b)** Heatmap showing the two-dimensional density of covarying genomic regions characterised by length (horizontal axis) and CpG density (vertical axis). The two panels compare regions assigned to early embryonic branches (left) versus late internal branches (right).

The two most prevalent patterns, accounting for over 50% of regions, comprised frequent loss of methylation at individual CpGs (pattern 1) or short stretches of contiguous CpGs (pattern 2) on a mostly methylated background. Pattern 3 comprised sporadic and block gain of methylation on a predominant unmethylated background. Pattern 4 was predominantly observed at the borders of CpG islands, where the background shifted from unmethylated to methylated, with considerable clone-to-clone variability in the distribution of methylation across this transition zone. Patterns 5 and 6 exhibited frequent state changes between unmethylated, half-methylated and fully methylated in, respectively, shorter or longer stretches of contiguous CpGs. Finally, patterns 7 and 8 comprised long blocks of methylation gain across a whole CpG island that was typically unmethylated.

Strikingly, a given covarying region almost always showed the same pattern of methylation heterogeneity across donors (note the superposition of points from different donors in **Extended Figure 7**). This suggests that, for a given locus in the genome, the pattern of methylation laid down during embryogenesis is conserved among individuals, even though there is extensive variation within the same donor across different regions. Presumably, then, local DNA sequence content and other epigenetic factors dictate the methylation patterns observed at that site, as has been previously noted for partially methylated domains^40^.

### Genomic properties of covarying regions

To delineate the properties of regions showing accelerated methylation change during early embryogenesis, we compared the set of covarying regions assigned to branches finished before 40 mutations (early embryonic) with the set assigned to internal branches starting after 60 mutations (late internal; 14,195 covarying regions; **Table S3**). Early embryonic covarying regions were longer, had lower CpG density and were less likely to occur in CpG islands than covarying clusters of change acquired postnatally (**Figure 3b**).

We next compared the histone and transcription factor binding properties of the covarying regions with a randomly drawn set of genomic regions matched for chromosome, region length and CpG density. The repressive H3K27 trimethylation histone mark was twofold enriched in early embryonic regions – whereas about 5% of bases in the control regions were positive for the mark, 10% in early embryonic covarying regions were positive (q<0.0001; chi-squared test; **Figure 4a**). In addition, early embryonic regions were >50% depleted for the activating histone mark H3K36 trimethylation (q<0.0001; **Figure 4a**). They were generally distributed towards heterochromatin regions and away from actively transcribed regions (**Figure 4b**). In contrast, covarying regions assigned to late internal branches, acquired postnatally, were particularly enriched for the histone modifications marking active regions of the chromosome such as H3K4 methylation and H3K9 acetylation (**Figure 4a-b**). Patterns of transcription factor binding mirrored the findings from histone marks – whereas covarying regions assigned to late internal branches were strongly enriched for many transcription factors, their binding to early embryonic regions generally showed minimal enrichment or even depletion (**Extended Figure 9**).

**Figure 4.**
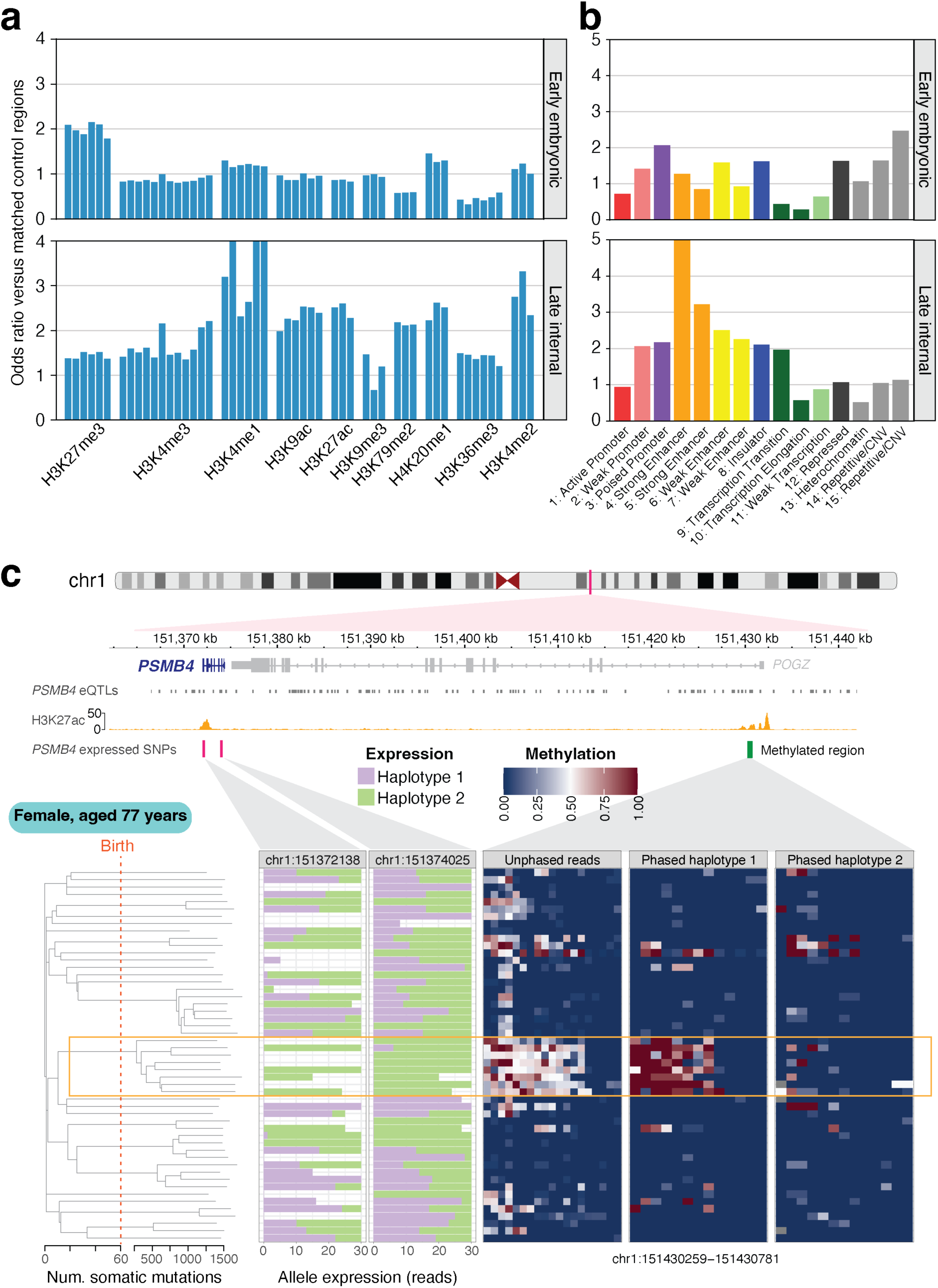
Phenotypic associations of methylation changes acquired during embryonic development. **(a)** Barplots showing odds ratios (vertical axis) for enrichment of individual chromatin marks (horizontal axis) in regions acquiring clustered methylation changes in early embryogenesis (top) and late internal branches (bottom), compared to control regions matched for chromosome, length and CpG density. The multiple bars within each chromatin mark represent independent datasets from the K562 myeloid leukaemia cell line maintained in ENCODE. **(b)** Barplots showing odds ratios (vertical axis) for enrichment of chromatin states inferred by ENCODE using chromHMM (horizontal axis) in regions acquiring clustered methylation changes in early embryogenesis (top) and late internal branches (bottom), compared to control regions matched for length and CpG density. **(c)** Monoallelic expression of *PSMB4* in the 77-year-old female donor. The top panel shows the region of chromosome 1 containing *PSMB4*, including tracks for H3K27 acetylation (marking active enhancers) and eQTLs for *PSMB4*. The bottom panels show, left to right, the phylogenetic tree, allele-specific expression data for two expressed, heterozygous SNPs in the gene and methylation heatmaps for an enhancer element containing eQTLs for *PSMB4*. The donor has a heterozygous SNP within this latter region, enabling much of the methylation data to be phased to the two parental haplotypes. The orange box highlights an early embryonic clade that has acquired heterozygous methylation and shows monoallelic expression of *PSMB4*.

To identify potential transcriptional consequences of methylation changes, we used Memento on colony-level scRNA-sequencing data to identify clades where there was monoallelic expression of transcribed heterozygous SNPs. Outside of the expected monoallelic expression associated with X inactivation (**Extended Figure 10a**), we found 12 instances of an autosomal gene showing monoallelic expression assigned to an embryonic branch of the tree. Linking these to relevant methylation changes proved challenging because of our imperfect knowledge of regulatory regions for any given gene, hence we constrained the search space to regions overlying known eQTLs for the given gene. We found two examples with heterozygous methylation at an eQTL region linked to monoallelic expression of the gene in that clade (**Figure 4c**; **Extended Figure 10b**). While this suggests that heterogeneous methylation laid down in early embryogenesis could affect transcription, a much more highly powered study would be required to quantify this fully.

### *BRCA1* promoter methylation during embryogenesis causes breast cancer decades later

Epidemiological studies have shown that methylation of the *BRCA1* promoter can be detected in the peripheral blood of about 5% of women^41^, and this methylation is associated with a 2-3-fold increased risk for breast and high-grade ovarian cancers^41–43^. Interestingly, this methylation is found in only a fraction of blood cells; occurs in an equal proportion of cord blood samples as adults; and is not correlated with pathogenic germline *BRCA1* mutations^41,43,44^. To assess whether aberrant *BRCA1* methylation occurred during early embryonic development, we studied three women with triple negative breast cancer and evidence of methylation of the *BRCA1* promoter in their peripheral blood. None had germline *BRCA1* mutations.

In all three women, *BRCA1* promoter methylation was found in 4.7-26.2% of single-cell-derived colonies from peripheral blood (**Figure 5a**). In each case, all colonies carrying gain of methylation derived from a single embryonic precursor cell, evidenced by the fact that positive colonies shared the same 10-20 somatic mutations. Two women had a heterozygous germline SNP within the *BRCA1* promoter – in both, the abnormality was phased to a single parental allele, confirming that it was acquired as a heterozygous stretch of gained methylation in a single embryonic cell **(Extended Figure 11**).

**Figure 5.**
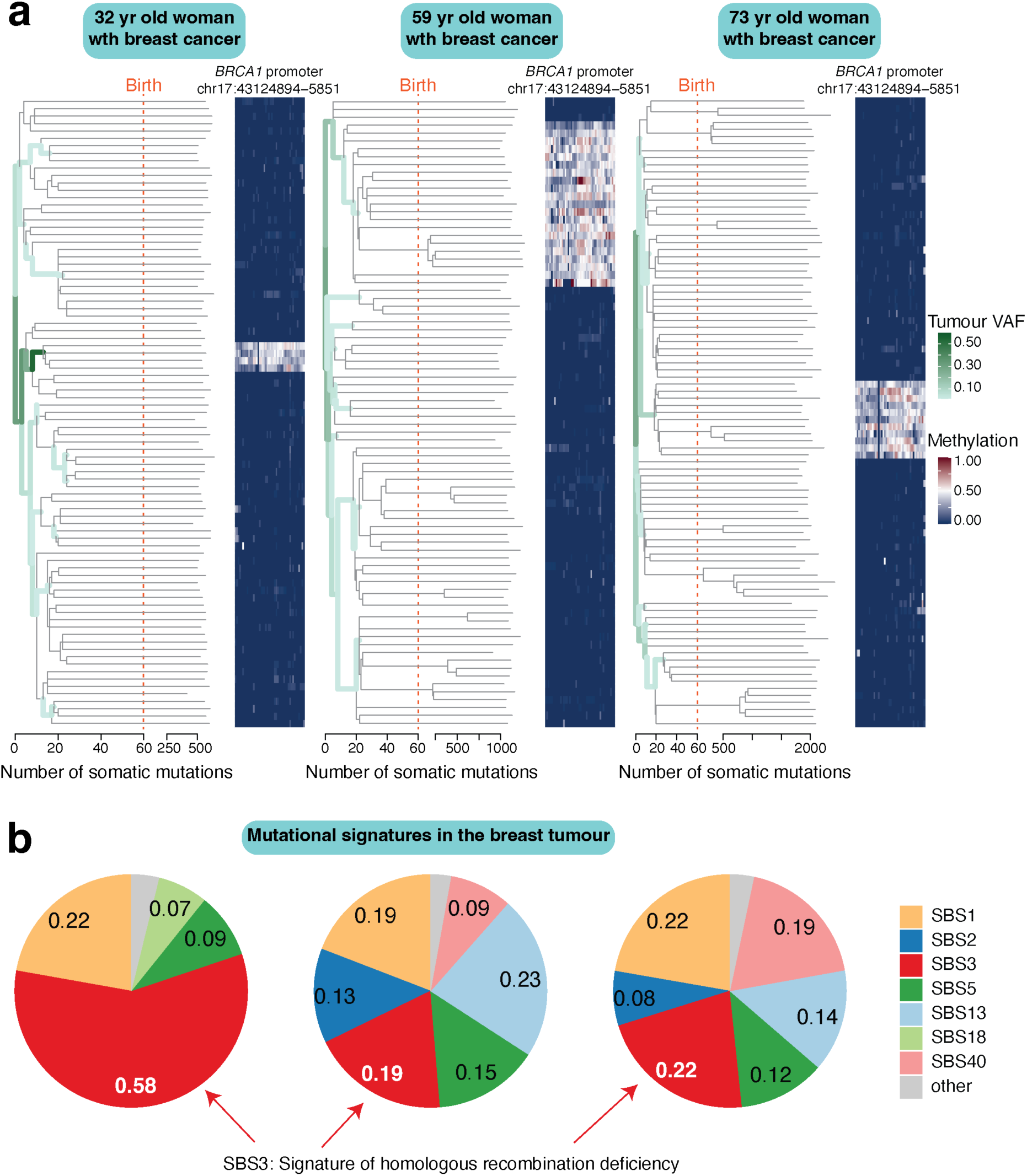
Embryonic methylation of *BRCA1* associated with breast cancer decades later. **(a)** Phylogenetic trees (left) alongside heatmaps (right) showing colony-specific methylation profiles for the *BRCA1* promoter across three women with breast cancer. In the phylogenetic trees, the axis for the first 60 mutations of molecular time has been stretched to enable visualisation of clonal structure generated during foetal development. The colouring of early branches depicts the average variant allele fraction (VAF) of mutations assigned to that branch in the breast cancer from the same woman. **(b)** Pie charts showing the attribution of somatic mutations in the breast cancer to the COSMIC mutational signatures, noting that SBS3 is the typical mutational signature of homologous recombination deficiency (including *BRCA1* loss).

We also sequenced the breast cancers from each of the women. None had somatic mutations in *BRCA1*, but all three had loss-of-heterozygosity of the gene resulting in loss of the unmethylated allele (**Extended Figure 12**). The signatures of somatic mutations in the three tumours had all the hallmarks of functional BRCA1 deficiency^45,46^ – a high fraction of substitutions with the mutational signature SBS3 (**Figure 5b**); large numbers of indels; and genomic instability characterised by frequent tandem duplications (**Extended Figure 12**).

We took the set of mutations assigned to the early branches of the phylogenetic tree from peripheral blood and estimated the variant allele fraction of each mutation in the breast cancer from that woman (**Figure 5a**). Mutations from the branch carrying *BRCA1* promoter methylation were present at high allele fraction in the tumour, confirming that the same embryonic cell was the ancestral precursor of the cancer clone and the blood colonies showing methylation.

## Discussion

As the nascent human grows from a few hundred to a few thousand cells, each embryonic cell lays down its own methylation fingerprint at >70,000 regions genome-wide – a fingerprint faithfully imparted to future descendant cells regardless of what germ layer, what organ, what niche they are destined for. This begs the ontological question of why such heterogeneity exists; to which we proffer three possible hypotheses. In the first, a *stochastic* hypothesis, the rapid pace of early embryogenesis means that cells invest less in specifying consistent methylation states at genomic regions with minimal functional import, leading to more haphazard demethylation and remethylation at those sites. The low CpG density, infrequent transcriptional consequences and enrichment of H3K27me3, a repressive mark laid down by the PRC2 polycomb repressive complex^47,48^, at these regions provide support to this hypothesis. The second, a *programmed* hypothesis, would posit that each cell’s methylation fingerprint encodes some past or future property of the cell that we are yet to discover – much as cell type specification is encoded by methylation changes acquired during organogenesis, perhaps there are other traits recorded in this embryonic methylome, such as left/right patterning or priming towards pro-/anti-inflammatory states^49^. The third hypothesis, *deliberate heterogeneity*, argues that heterogeneity is itself the goal, ensuring uniqueness of each embryonic cell and extensive phenotypic diversity within our tissues. In support of this hypothesis is the heterogeneous methylation observed at the protocadherin gene cluster, causing each neuron to express a unique protocadherin profile at its surface, enabling neurites to distinguish self and non-self during circuit assembly^50,51^. We find that protocadherin methylation heterogeneity is already partially generated in the same wave of embryonic change as seen across the rest of the genome, something that can enable clonality inference across tissues^52^.

So-called epigenome-wide association studies have identified correlations of methylation levels at specific CpGs with risk of various diseases^53–55^, typically based on comparisons of bulk methylation levels in blood or saliva between cases and controls. Making causal inferences in such studies is challenging^56^, however, because the cells assayed are typically not the cell types implicated in disease pathobiology and, furthermore, cases are often profiled after disease onset, meaning that methylation changes can be a consequence of the disease or its treatment rather than a cause. The approach reported here, exemplified for methylation of the *BRCA1* promoter in breast and ovarian cancer, defines a blueprint for reframing epigenetic association studies – phylogenetic analysis enables accurate timing of acquisition of a given methylation change, establishing whether it antedates disease development. In addition, for methylation changes that precede gastrulation, like *BRCA1* methylation, we can profile cells from any germ layer, knowing that they will also be present in the cell types relevant for the pathobiology of the disease. The tens of thousands of genomic regions with heterogeneity acquired during early embryogenesis are conserved across individuals, meaning that any causal effects on disease pathogenesis will be recurrent, and therefore amenable to association studies. This is a particularly exciting opportunity for conditions hypothesised to have epigenetic origins in foetal life^57^, including cancer^58^, metabolic diseases and neurodevelopmental disorders.

## METHODS

### Samples

The cord blood mononuclear cells (MNCs) of donor CB002 were provided by StemCell Technologies (catalogue number 70007). Bone marrow from normal healthy individuals (KX001 and KX004), peripheral blood and spleen (KX004) and bladder samples (from KX004, taken from the dome of the bladder) were obtained from Cambridge Biorepository for Translational Medicine. The samples were collected at the time of abdominal organ harvest (Cambridgeshire Research Ethics Committee reference 15/EE/0152). All samples were collected under these approved studies, with informed consent from patients’ relatives to use the materials for the research undertaken here and publish the results.

The TNBC patients (PD63266, PD63267 and PD63268) were recruited at the Haukeland University Hospital in Bergen, Norway. PD63266 and PD63267 were part of the DDP trial^59^ (REC-approval Norway: REK-vest 079.06), and PD63268 was part of PETREMAC trial^60^ (REK-vest 2015/1493; 2015-002816-34).The recruited individuals had tumours in which homologous repair deficiency (HRD) was detected (HRD score >42) but did not carry known germline or somatic homologous repair deficiency pathogenic variants, such as *BRCA1* or *BRCA2*. All samples were collected under the approved studies quoted, with informed consent from patients to use the materials for the research undertaken here and publish the results.

All samples were anonymised and handled and processed in accordance with HTA guidelines. No sample size determination, randomisation or blinding was done, and all samples were included in the analysis, except if they failed library preparation or sequencing.

### Isolation of MNCs from peripheral blood

Whole blood was diluted 1:1 with PBS and Lymphoprep density gradient centrifugation (STEMCELL Technologies) was used to isolate MNCs. Samples had their red cells lysed with RBC lysis buffer (BioLegend) and then EasySep human whole blood CD34 positive selection kit (STEMCELL Technologies) was used per manufacturer’s instructions.

### Fluorescence-activated cell sorting

CD34 enriched samples were centrifuged and resuspended in PBS/3%FBS that contained an antibody panel, which consisted of: CD3/FITC, CD90/PE, CD49f/PECy5, CD38/PECy7, CD33/APC, CD19/A700, CD34/APCCy7, CD45RA/BV421 and Zombie/Aqua. After staining, washing, and resuspension, the samples were sorted using either a BD Aria III or BD Aria Fusion cell sorter (BD Biosciences) at the NIHR Cambridge BRC Cell Phenotyping hub to obtain HSC pool cells (Lin− CD34+ CD38− CD45RA−).

### Single-cell colony expansion in vitro

Single phenotypic hematopoietic stem cells were index-sorted into 96-well plates containing feeder-free, cytokine-supplemented medium (MEM; consisting of StemPro Nutrients (0.035%, Stem Cell Technologies), l-glutamine (1%, ThermoFisher), penicillin-streptomycin (1%, ThermoFisher) and cytokines (SCF, 100 ng ml−1; FLT3, 20 ng ml−1; TPO, 100 ng ml−1; EPO, 3 ng ml−1; IL-6, 50 ng ml−1; IL-3, 10 ng ml−1; IL-11, 50 ng ml−1; GM-CSF, 20 ng ml−1; IL-2, 10 ng ml−1; IL-7, 20 ng ml−1; lipids, 50 ng ml−1), which promotes granulocyte, monocyte, erythroid and natural killer cell differentiation and proliferation. Cells were incubated at 37°C for three weeks, with colonies supplemented with fresh medium at day 14 if necessary. At approximately 21 days, colonies were assessed by size and harvested for DNA extraction based on cell count: larger colonies (with over 3,000 cells) were processed using the DNeasy 96 blood and tissue plate kit (Qiagen), while smaller colonies (containing 200 - 3,000 cells) were processed using the Arcturus Picopure DNA Extraction kit (ThermoFisher), both as per manufacturer’s instructions.

### TNBC patient derived colonies

After DNA was extracted from the single-cell derived colonies, *BRCA1* methylation status was determined using amplicon methylation sequencing of the genomic region chr17:43125171-43125550 (GRCh38). Read mapping was done on Illumina DRAGEN Bio-IT platform. The frequency of hypermethylated reads (variant epiallele frequency, VEF) was quantified and phasing of methylation for heterozygous individuals was performed using R/Bioconductor package epialleleR (https://doi.org/10.1093/gigascience/giad087). Colonies in which *BRCA1* methylation was detected as well as an unmethylated control set (up to a total of 96 colonies) were selected for combined whole genome and whole genome methylation sequencing (EM-seq).

### Whole-genome sequencing of colonies

Between 1 and 5 ng of DNA was extracted from each colony and the Hiseq X or the NovaSeq platforms (Illumina) were used for whole-genome sequencing, at mean of 14x coverage. The 150bp paired end reads generated were aligned with BWA-MEM to the human reference genome (NCBI build 37 (GRCh37d5) for CB002, KX001 and KX004; build 38 (GRCh38) for PD63266, PD63267 and PD63268).

### scRNA sequencing

Colonies from CB002 and KX004 that had over 3000 cells at 21 days in culture were split in half prior to colony phenotyping and then transferred to wells in fresh U bottomed 96-well plates (ThermoFisher). Each colony was topped up with 75ul of fresh MEM media and incubated at 37C for an additional 7 days. Plates were then centrifuged (5 minutes at 500 x g), media was discarded, and the cells were resuspended in 50ul of PBS/3%FCS containing CD45/PC5, CD41/FITC, CD11b/APCCy7, CD14/PC7, CD15/BV421, GlyA/PE and Zombie/Aqua (30min at 4C). After washing, cells were resuspended in 150ul PBS/3%FCS and transferred to individual FACS tubes for sorting.

Per individual, 16 mature cells (predominantly granulocytes and monocytes) from 96 colonies were single-cell sorted for scRNAseq into single wells in 96-well plates containing lysis buffer. The lysis buffer contained SUPERase-ln RNAse inhibitor (ThermoFisher (20Uul)), Triton-X (Sigma Aldrich, 0.2%), Triton-X (Sigma Aldrich, 0.8%), 100mM DTT (Takara Bio), 10mM dNTP (ThermoFisher), ERCCs (1:250,000) and nuclease free H2O. The NEBNext scRNA (New England Biolabs) sequencing protocol was followed, which produces full length transcriptomes. Illumina HiSeq or NovaSeq platforms were used to generate short, paired-end reads, which were aligned with STAR to the human reference genome (NCBI build 37: GRCh37d5; 1000Genomes_hs37d5).

### Variant calling

Somatic alterations were identified using a suite of bioinformatic pipelines run against an unmatched synthetic normal genome. Single nucleotide variants (SNVs) and small insertions/deletions (indels) were called using CaVEMan^61^ and Pindel^62^, respectively. Autosomal and female X-chromosome copy number alterations (CNAs) were profile-analysed using ASCAT^63^ against a single selected sample from each individual; the sample had coverage >15x, no Y-chromosome loss, and was a singleton in the phylogeny (no coalescences post-birth). For male sex chromosomes, CNAs were determined by calculating binned read counts (500-bp windows) via BRASS and evaluating mean X and Y chromosome coverage ratios, with all copy number calls undergoing final visual curation.

### Filtering at the colony level

Samples were excluded from the final dataset based on low coverage, technical duplication, or evidence of non-clonality and contamination. Non-clonal colonies were identified by evaluating variant allele frequency (VAF) distribution plots or having a peak VAF threshold <0.4, except in the cord-blood samples where the 0.4 threshold was less stringently applied since the low mutation burden contributes to higher variability of VAFs.

### Construction of phylogenetic trees

Phylogenetic trees were reconstructed from clonal somatic mutation data using a multi-step pipeline, as described^33^. First, a genotype matrix of mutation calls was generated for all colonies within each donor (if at least 2 reads supported a variant, it was marked present; if 0 reads supported the variant and depth was at least 6, it was marked absent; otherwise it was marked unknown; less than 2% of variants were marked unknown). From this matrix, a phylogenetic tree topology was reconstructed using the maximum parsimony-based MPBoot algorithm. Since it outputs an unscaled phylogeny, we applied a maximum likelihood approach on the original count data to assign mutations to a branch of the generated phylogeny (https://github.com/NickWilliamsSanger/treemut), as previously described^64^. To account for variations in sequencing depth across colonies, terminal branch lengths — which represent colony-specific mutations — were corrected based on calculated mutation detection sensitivity from genome coverage.

### TNBC-patient derived tumour samples

The patients had large primary tumours and the tumour samples were taken from biopsies taken at time of diagnosis/recruitment in the trial, before any treatment. The samples were frozen in nitrogen immediately after sampling, the WGS libraries were prepared with Lucigen’s kit according to manufacturer’s instructions. The tumour samples were sequenced to a median WGS depth of over 70x. The mapping and mutation calling was done on Illumina’s Dragen server, using their in-built pipelines. *BRCA1* methylation sequencing, methylation quantification and phasing was performed as described above for the TNBC patient-derived colonies. PD63266 and PD63268 carried a heterozygous SNP (rs799905) in the *BRCA1* promoter area and had LOH of the unmethylated allele in the tumour; the bulk tumour variant epiallele frequency (VEF) was 0.68 and 0.79, respectively. PD63267 has a homozygous SNP (rs799905) and a bulk tumour VEF of 0.21.

### Whole genome methylation sequencing

Samples were added to PUC19 (New England Biolabs), sheared using Covaris sonication, polished using end tail repair and split into two volumes in a 3:2 ratio, where the larger volume was used for preparing methylation libraries and the smaller volume was used for WGS library preparation. After EM-seq (New England Biolabs) library preparation was done, the samples underwent 12 cycles of PCR amplification and 10% PhiX was added.

### Methylation bioinformatics

Initial quality control of raw reads was done using FASTQC, then TrimGalore was used to hard-clip 5’ ends and discard reads shorter than 20bp. Another round of FASTQC was applied before alignment. Read-mapping, methylation calling and read deduplication was done with Bismark^65^ and bam files were sorted with Picard Tools. Qualimap was used to generate genome alignment QC metrics.

Data was then imported into cpgBuildData (code base is available at https://gitlab.internal.sanger.ac.uk/km28/cpgbuilddata), which generates integer count matrices of methylated and unmethylated reads for each CpG site in each sample, and annotates (using the annotatr R library) the CpG sites with information on CpG context, genomic region, chromatin marks from the haematopoietic stem cell line K562^66^, genes and RRBS derived methylation data for differentiated haematopoietic cells (C000S5A_monocytes, C004GD_neutrophils, S002R551_erythroblast, S002S351_erythroblast from the BLUEPRINT consortium^67^.

### Phasing methylation data

When a CpG is near a heterozygous SNP then it is possible to group methylation reads that overlap the SNP into those that carry the SNP and those that do not. Moreover, if the SNPs themselves are phased into haplotypes then it is possible measure the methylation status at the level of the haplotype over potentially extended contiguous regions of the genome. To achieve this, firstly we call germline variants on a reasonably deeply WGS sequenced (>15X) bulk normal from the donor of interest (deepVariant 1.3.0, flag model_type set to WGS). Then, additional mapped samples from the same individual are utilised to perform limited read backed phasing using the “*whatshap phase*” command of WhatsHap 2.3^68^. This groups SNPs into phase sets consisting of typically very short haplotypes saving the information in VCF format. Next this VCF is statistically phased using shapeit 4.2 with the 1000 genomes haplotype reference panel and run using the “-use-PS” flag, set to 0.0001, to incorporate the read backed phasing information^69^. Again, the result is saved in a VCF of phased SNPS, where each SNP has a phased genotype “1 I 0” or “0 I 1” representing arbitrarily designated maternal or paternal haplotype carrying the SNP, respectively.

Our method only supports directional libraries where reads are designated as being original top strand (OT) or original bottom strand (OB). The input Bismark BAM file is split into a BAM only containing the OT reads, and one containing just the OB reads. The phased SNP VCF file is first filtered to include only heterozygous variants and then to exclude SNPs that either overlap reference CpGs or overlap newly created CpGs due to the alternative allele. The resulting file is then bisulphite converted into OT and OB specific versions, where for the OT version both reference and alternative alleles are converted so that C -> T and in the OB version both alleles are converted so that G -> A. Both OT and OB are then filtered to remove variants where the reference allele is equal to the alternative allele. The reads in the OT BAM are then interrogated for overlaps with the variants in the OT VCF using the whatshap haplotag command. This splits the OT BAM into maternally derived reads OT(MT), paternally derived reads OT(PT), and unphased reads OT(U). The OB BAM is similarly split. Then the corresponding BAMs are merged e.g. OT(MT) + OB(MT) = MT, and then finally the bismark command “bismark_methylation_extractor --ignore_r2 2 --ignore_3prime_r2 2 --bedGraph --counts --gzip -p --no_overlap” is executed on each of the combined files to give a separate Bismark methylation count files MT, PT and Unphased.

### Assignment of current and ancestral methylation states

Colonies were filtered to those for which median autosomal dyadic coverage was equal to or above 8. CpG sites for which aggregate dyadic depth of post QC samples differ from the autosomal median by a factor of more than 3 were removed (this was motivated by the filters used in the 1000 genomes project with the aim of eliminating regions with anomalously high or low coverage since mapping issues and artefacts are more likely to occur there). CpG sites where the aggregate dyadic forward strand depth differs from the aggregate dyadic reverse strand depth by more than a factor of 3 were also removed since the initial QC analysis identified some sites with different forward/reverse depth and it is possible that the composition of the original top/bottom strand is different, thus influencing their “sequenceability”. In addition, CpG sites that overlap germline SNPs of the sample of interest were excluded as well as sites that overlap somatic SNVs, which have been called in any of the samples of the donor of interest; this was to remove artefacts. Lastly, only sites that were missing in less than 10% of samples per donor (defined as more than 3 reads on forward and reverse strands per sample) to ensure sufficient sample size and avoid excessive “guessing” by the algorithm to arrive at a stable solution.

### Memento algorithm

A full description of the Memento algorithm is provided in **Supplementary Methods**. It runs on the each CpG in the genome separately. We assume a phylogenetic tree represents the ground truth of cell division history. We generated phylogenetic trees from whole genome sequencing (WGS) data of single-cell derived hematopoietic stem cell (HSC) colonies and used the patterns of shared and unique somatic mutations to produce gold-standard lineage trees. In a tree, the tip nodes represent individual cells, the root node represents the most recent common ancestor (MRCA) of all sampled cells, each branching point represents a cell division and each branch represents a lineage. We posit a state is inherited from the parent node by the child node unless a change of state occurs along the lineage, in which case the child’s memory of previous states is lost – that is, a state has Markovian properties. Since Memento was developed for inferring historic methylation states of CpG sites, we implemented three different state models (**Extended Figures 1-2**). It can be used on male sex chromosome sites (two-state), unphased autosomal sites (three-states) and phased autosomal and female sex chromosome sites (four-state model).

Memento is established as an expectation-maximisation algorithm to infer the starting (zygote) methylation state, branch changes and error profiles that maximise the likelihood of the observed data, which comprises numbers of methylated and unmethylated reads at a given CpG across tips of a known phylogenetic tree.

#### Expectation step

We assume that the number of reads reporting a methylated allele at a given CpG is binomially distributed, with parameters depending on error rates and the latent variable, *C_K_* ≝ {*c_k_*, *k* ∈ *K*}, which is the set of (unknown) methylation changes across the *K* branches of the tree to be inferred. So, in the three-state model (fully unmethylated; fully methylated or heterozygously methylated), and using *D* ≝ {(*x_i_*, *n_i_*), *i* ∈ 1, … , *N*} for the set of observed read counts across tips, *γ* for the probability of a methylated base-call when true status of that base was methylated and *δ* for the probability of an unmethylated base-call when the true status was unmethylated, we have for each colony:

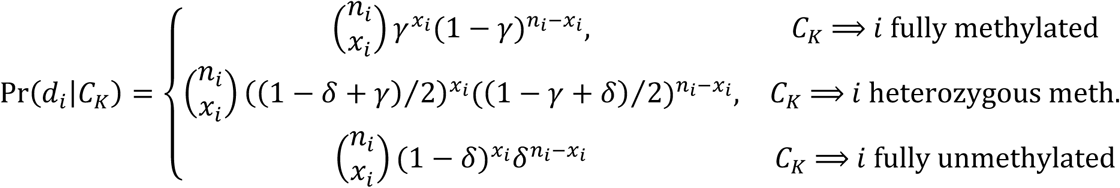

Then, for a given set of methylation changes on the phylogeny, *C_K_*, the full likelihood of the data is the product of these values across all tips.

The expectation step concludes by using a naïve Bayesian classifier to infer which set of branch changes has the highest posterior probability –

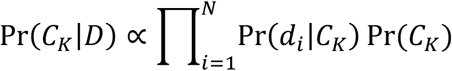

where the prior, Pr(*C_K_*), is the product across all branches of the tree of the branch length in molecular time (here, number of somatic mutations) and the rate of the given methylation change (or non-change) per unit molecular time.

For small trees, we can exhaustively calculate Pr(*C_K_*|*D*) for every possible set of zygote starting states and downstream branch-level changes. For large trees, this becomes computationally prohibitive, so we split the large tree into subtrees, calculate exhaustively for each subtree starting at the tips, and propagate towards the root of the tree using the chain rule for conditional probabilities.

#### Maximisation step

Given the *C_K_* that has the highest posterior probability, we can then update our estimates of the base call probabilities *γ* and *δ* from the inferred tip states under *C_K_* using standard maximum likelihood equations.

We iterate through the expectation and maximisation steps until convergence is achieved, usually fewer than 5 iterations.

### Clustering algorithm

To evaluate for regional clustering of methylation changes on a given branch of the phylogenetic tree, we used a distance-dependent Chinese Restaurant Process^36^. Adapting the model to our use case, we generate a partition over the genome of CpG sites into regional clusters defined by similar distribution of methylation changes on a given branch. More formally^36^, we let *c_i_* be the cluster assignment of the *i*th CpG; *d_ij_* be the distance (in base pairs) between the *i*th CpG and the *j*th CpG on a given chromosome; and *D* be the set of all distance measurements. For the distance-dependent Chinese Restaurant Process, CpGs are independently assigned to clusters according to the following multinomial probabilities –

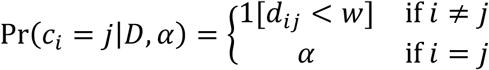

where *w* is the window-size expressed in number of CpGs, here set at 5, and *α* is the scaling factor of the Dirichlet process, here set at 1. We use a Gibbs sampler to draw from the posterior distribution following the framework described^36^.

Running this analysis on subsets of our data revealed that the Dirichlet process tended to identify statistically separated clusters of methylation changes when a given branch of a phylogenetic tree carried 4 or more changes of the same type within a window of 10 consecutive CpGs. Since it was computationally infeasible to run the Dirichlet process inference on all branches of all patients, we developed a heuristic algorithm based on these parameters. Using the Memento calls for each branch of the phylogenetic tree, the algorithm seeks any cluster of up to 10 CpGs, spanning no more than 5kb, in which 4 or more CpGs have acquired the same methylation change (such as both alleles unmethylated to one of two alleles methylated). The cluster is extended until these criteria were no longer satisfied.

### Genomic properties of regions undergoing clustered methylation changes

The clustering algorithm described in the previous section generated branch-specific sets of genomic regions enriched for a single type of methylation change, which we term covarying genomic regions. Branches of each phylogenetic tree were classified into 5 categories:

- Embryonic – branches that finished before 40 mutations of molecular time;
- Late internal – Branches than started after 40 mutations of molecular time but were not terminal (that is, finished at an internal node, not a tip);
- Terminal erythroid – Branches that finished at a tip for which the colony had a predominantly erythroid phenotype;
- Terminal non-erythroid – Branches that finished at a tip for which the colony had a predominantly non-erythroid phenotype;
- Unclassifiable – Branches that did not fit any of the above criteria (for example, a terminal branch that started before 40 mutations of molecular time).

We identified the set of covarying regions assigned to each category of branches. To define a set of genomic regions for downstream analysis of their properties, we ran an intersect function for all branches within that category within a donor and then an intersect across all donors.

For each covarying region in the set of regions assigned to a particular category of branches, such as those assigned to embryonic branches, we randomly sampled a control region from the whole genome that was matched for chromosome, region length and number of CpGs in the region. Datasets for histone ChIP-seq experiments, ChromHMM inferences and transcription factor binding sites for the hg19 build from the ENCODE consortium were downloaded at: https://hgdownload.gi.ucsc.edu/goldenPath/hg19/. Only histone marks and transcription factors with two or more independent experiments on the portal were analysed.

For each ENCODE dataset reporting an individual histone mark or transcription factor binding, odds ratios were calculated as the number of bases in the BED files overlapping observed regions in that category of branches versus the matched control regions.

### Defining patterns of methylation change acquired during embryogenesis

We defined the subset of covarying regions with methylation changes acquired during embryogenesis, widened to include 4 extra CpGs on either side for further context. We excluded those that occurred on the X chromosome because the patterns of methylation here would be dominated by the known changes associated with X inactivation in females, and those ≤25 CpGs or >50 CpGs, meaning that the final analysis included 3,129 covarying regions. For the three healthy donors, we identified the set of branches of the phylogenetic tree finishing before 40 mutations of molecular time that were not antecedents of other branches finishing before 40 mutations. Then, from the Memento output, for each covarying region, we inferred the methylation state of each CpG on each of the embryonic branches.

We generated two summary statistics from the inferred methylation states for each covarying region on each branch – (1) the mean methylation state (where each inferred state was 0, 0.5 or 1); and (2) the fraction of CpGs at which the inferred methylation state was different to the one preceding it. Typical distributions of these summary statistics across covarying regions are shown in **Extended Figure 7**. The aim was then to calculate the distance between any pair of covarying regions based on these summary statistics across each branch. To do this, we used the earth mover’s distance^39^ with equal weights for each branch. For two equal-sized sets of points distributed in n-dimensional space (2-dimensional in this case), this metric essentially estimates the minimum distance moved by one set of points to overlie the other set. From the distance matrix acquired by calculating the earth mover’s distance between each pair of covarying regions, we used hierarchical clustering with the ‘average’ cluster linkage function. This identified the 8 major clusters described in the manuscript, after excluding 3 outlier clusters containing <10 regions.

### Expressed SNP allele counts

The list of a donor’s heterozygous SNPs (generated during phasing) were filtered to those located within exons (from the UCSC database of exons of known genes in build 37 – R library TxDb.Hsapiens.UCSC.hg19.knownGene). There was a total of 82,214 SNPs in CB002 and 81,649 in KX004. Then, alleleCount was used to count reads of SNPs for each nucleotide per cell from the scRNA-sequencing output aligned to the genome (only positions with GoodDepth >0 were included); counts were then summed per colony. In total, 40,131 SNPs in CB002 and 35,202 SNPs in KX004 were included, but after requiring that at least 50% of colonies express a SNP, only 3,524 SNPs were included in subsequent analysis for CB002 and 1,813 for KX004. Raw counts were then subsampled to a maximum depth of 30 reads per colony. Memento in 3-state mode was used to find SNP sites that were assigned to have changed expression state (biallelic versus monoallelic on either parental copy) on an internal branch with at least 6 tips descending from it.

We then identified the set of eQTL sites attributed to that gene on the gtex portal (via the R library gtexr), and overlapped them with early embryonic clusters of CpG sites for which phased methylation data was available. We proceeded with visual analysis to find concordant patterns between expressed SNPs and parentally differentially methylated regions.

### *BRCA1* methylation locus

To infer *BRCA1* gene promoter methylation, we used the sites previously used by Nikolaienko et al^44^. The sites used were chosen because they overlap with the *BRCA1* gene promoter, are considered biologically relevant since they overlap with H3K27Ac (acetylation of lysine 27 on histone H3) mark, which is associated with higher activation of transcription and is an active enhancer, and the CpG sites located there have been used in previous case-control studies^41^. One of the regions used also overlaps with the SNP rs799905, which is in the BRCA1 gene body and can be used for determining allele specificity in individuals heterozygous for that SNP.

### Bladder or tumour variant count on the WGS-derived phylogeny

For KX004, we obtained the sets of variants for each embryonic branch of the phylogenetic tree built from the haematopoietic stem/progenitor cell colonies, specifically those branches that ended before 70 SNVs of molecular time. To obtain read counts of breast tumour SNVs present in the WGS-derived lineage trees of hematopoietic stem cells, we extracted all SNVs occurring on branches ending before 30 SNVs of molecular time. We then used mpileup from Samtools to count the number of variants present in the bam files of the bladder samples. These were then averaged across each branch for plotting.

### Mutational signatures

Mutational signatures in the breast cancer samples were assessed using somatic variant calls and R package deconstructSigs^70^.

## Code availability

Memento is made available at https://github.com/ldkregar/memento

## Software

- R version 4.4.1, BWA-MEM: version 0.7.17 (https://sourceforge.net/projects/bio-bwa/)
- cgpCaVEMan: version 1.11.2/1.13.14/1.14.1/1.15.1 (https://github.com/cancerit/CaVEMan)
- cgpPindel: version 2.2.5/3.2.0/3.3.0 (https://github.com/cancerit/cgpPindel)
- Brass: version 6.1.2/6.2.0/6.3.0/6.3.4 (https://github.com/cancerit/BRASS)
- ASCAT NGS: version 4.2.1/4.3.3/4.5.0 (https://github.com/cancerit/ascatNgs)
- VAGrENT: version 3.5.2/3.6.0/3.6.1 (https://github.com/cancerit/VAGrENT)
- GRIDSS: version 2.9.4 (https://github.com/PapenfussLab/gridss)
- MPBoot: version 1.1.0 (https://github.com/diepthihoang/mpboot)
- cgpVAF: version 2.4.0 (https://github.com/cancerit/vafCorrect)
- deconstructSigs: version 1.9.0 (https://github.com/raerose01/deconstructsigs)
- epialleleR version 1.8.1 (https://github.com/BBCG/epialleleR)
- Bismark: version v0.22.2 (https://www.bioinformatics.babraham.ac.uk/projects/bismark/)
- samtools: version 1.19/1.14 (https://github.com/samtools/samtools)
- Picard tools (https://broadinstitute.github.io/picard/)
- FASTQC (https://www.bioinformatics.babraham.ac.uk/projects/fastqc/)
- Trim Galore (https://www.bioinformatics.babraham.ac.uk/projects/trim_galore/)
- Qualimap (http://qualimap.conesalab.org)
- biobambam (https://github.com/gt1/biobambam2/releases)
- treemut (https://github.com/NickWilliamsSanger/treemut)
- whatshap: version 2.3 (https://whatshap.readthedocs.io/en/latest/)
- shapeit: version 4.2 (https://mathgen.stats.ox.ac.uk/genetics_software/shapeit/shapeit.html)
- alleleCount: version 4.3.0 (https://github.com/cancerit/allelecount)
- Memento (https://github.com/ldkregar/memento)

### ACKNOWLDEGEMENTS

This work was funded by Cancer Research UK (CRUK), the Wellcome Trust and the WBH Foundation. LDK was funded by a PhD fellowship from the Wellcome Trust Programme in Mathematical Genomics and Medicine. JL was funded through a Wellcome Trust Research Training Fellowship for Clinicians. The Nangalia lab is supported by CRUK, Wellcome core funding at Wellcome Sanger Institute, core funding at Wellcome-MRC Stem cell Institute, Alborada Trust, Blood Cancer United, WBH Foundation, Blood Cancer UK and Rosetrees Trust. JN is supported by CRUK. The Laurenti lab is supported by the British Council, core support grants by Wellcome and Medical Research Council (MRC) to the Wellcome-MRC Cambridge Stem Cell Institute, Alborada, WBH Foundation, Blood Cancer United and Blood Cancer UK. This research was funded in part by the Wellcome Trust (107630/Z/15/Z). For the purpose of Open Access, the author will apply a CC BY public copyright licence to any Author Accepted Manuscript version arising from this submission.

## AUTHOR CONTRIBUTIONS

JN, PJC, LY and SK designed the experiments. JL developed the method for dual WGS/EM-sequencing of blood colonies and generated sequencing data, with assistance from MQ, MM and NMS. LDK developed Memento and downstream statistical methods, with PJC, NW, KD and MP providing assistance and advice. EM did cell isolation, clonal expansion and DNA extraction from the normal blood controls under supervision from EL. ON, LBG, PEL and SK oversaw the clinical data collection and curation, cell isolation, clonal expansion and DNA extraction from the patients with breast cancer. AL performed laser capture microdissection and sequencing of bladder samples, under supervision of IM. NW, KM and JL developed computational infrastructure including CpGdataaccess for methylation data curation. EM and MSC built phylogenetic trees. ON did the mutational signature analysis, overseen by SK. LDK, ON, SK and PJC prepared the figures. LDK interpreted the data, with support from PJC and JN. LDK and PJC drafted and revised the manuscript, with input from all authors. JN and PJC directed the research.

## EXTENDED TABLE AND FIGURES

**Table S1.** Details of research subjects included in the study.

| **Donor ID** | **Age** | **Sex** | **WGS + WGMS colonies** | **Colony source (n)** | **Disease status** | **HRD score** |
|---|---|---|---|---|---|---|
| **CB002 (PD45517)** | 0 | F | 95 | Cord blood | Healthy normal |  |
| **KX001 (PD40521)** | 29 | M | 94 | Bone marrow |  |  |
| **KX004 (PD45534)** | 77 | F | 252 | Bone marrow (73), peripheral blood (67), spleen (112) |  |  |
| **PD63266** | 32 | F | 85 | WBC frozen on DMSO | Locally advanced primary breast cancer, triple-negative subtype | 98 |
| **PD63267** | 59 | F | 80 | WBC frozen on DMSO |  | 56 |
| **PD63268** | 73 | F | 89 | CPT fresh drawn at follow-up |  | 88 |

**Extended Figure 1.**
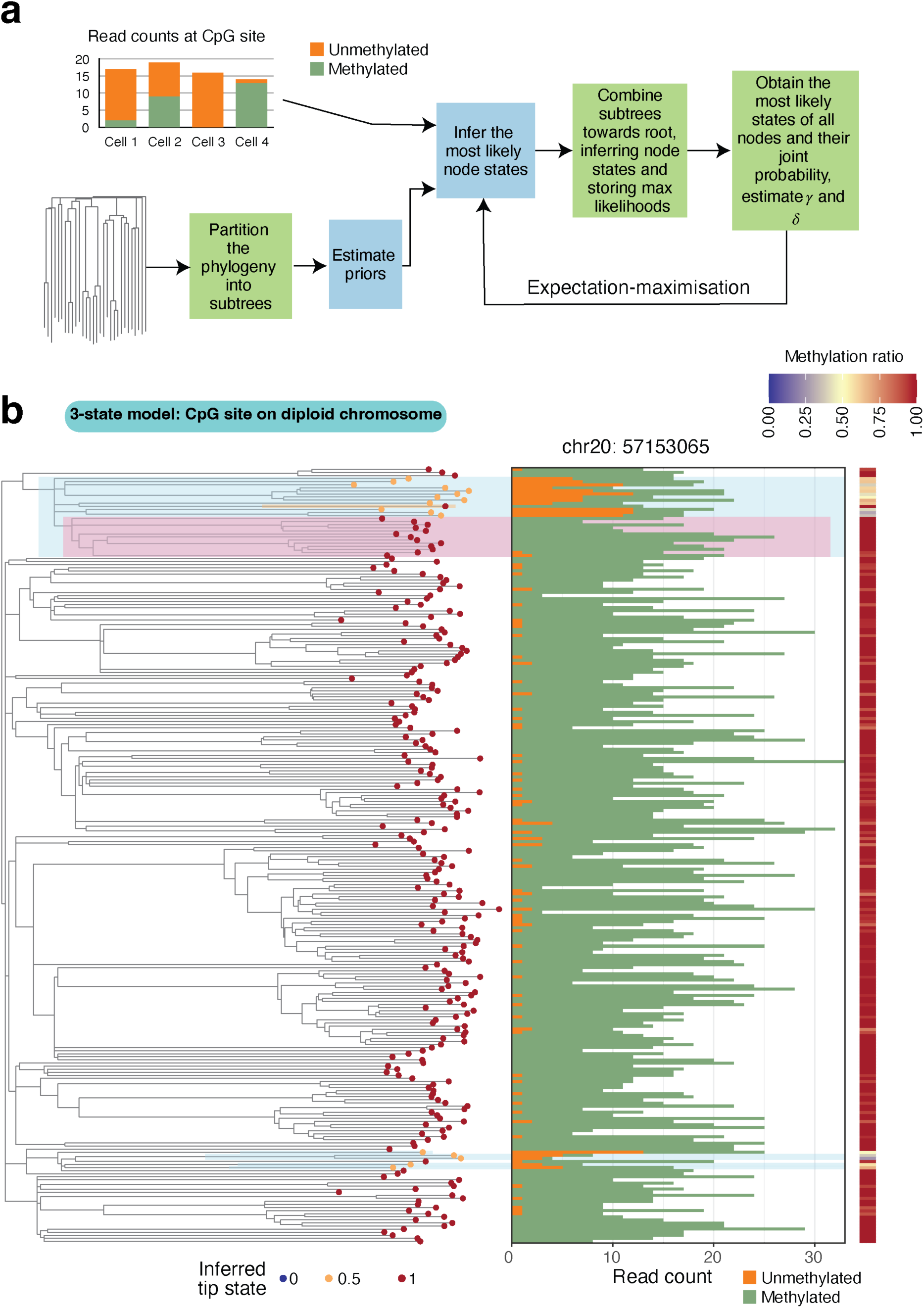
The Memento algorithm to assign methylation changes to phylogenetic trees. **(a)** For a given CpG in the genome, Memento takes as input counts of methylated and unmethylated reads at each colony and the phylogenetic tree describing the clonal relationships of those colonies. Using an expectation-maximisation algorithm, the algorithm identifies the set of branch-level changes and sequencing error rates (γ and δ) that maximise the likelihood of the observed data. Overfitting is penalised by using priors for the expected rate of methylation change. For large phylogenies, it is more computationally efficient to break the tree into several subtrees and compute combined likelihoods with Bayes’ rule. Outputs from Memento are a set of methylation changes assigned to particular branches, estimated tip and internal node states and inferred sequencing error rates. **(b)** Example of Memento input and output data for the 77-year-old female donor. The phylogenetic tree is shown on the left – the scale of the first 60 somatic mutations has been stretched to enable visualisation of the clonal structure established during foetal development. The observed counts of methylated and unmethylated reads for a given CpG on chromosome 20 are shown in the stacked barplot, and the proportions in the heatmap to the far right. The inferred methylation state for each colony is shown as a coloured dot on the tips of the phylogenetic tree and clades to which methylation changes have been assigned shown as boxes. Note that this example shows a heterozygous loss in methylation in a clade towards the top of the panel (pale blue box) which subsequently reverts to fully methylated in a subclade (pink box).

**Extended Figure 2.**
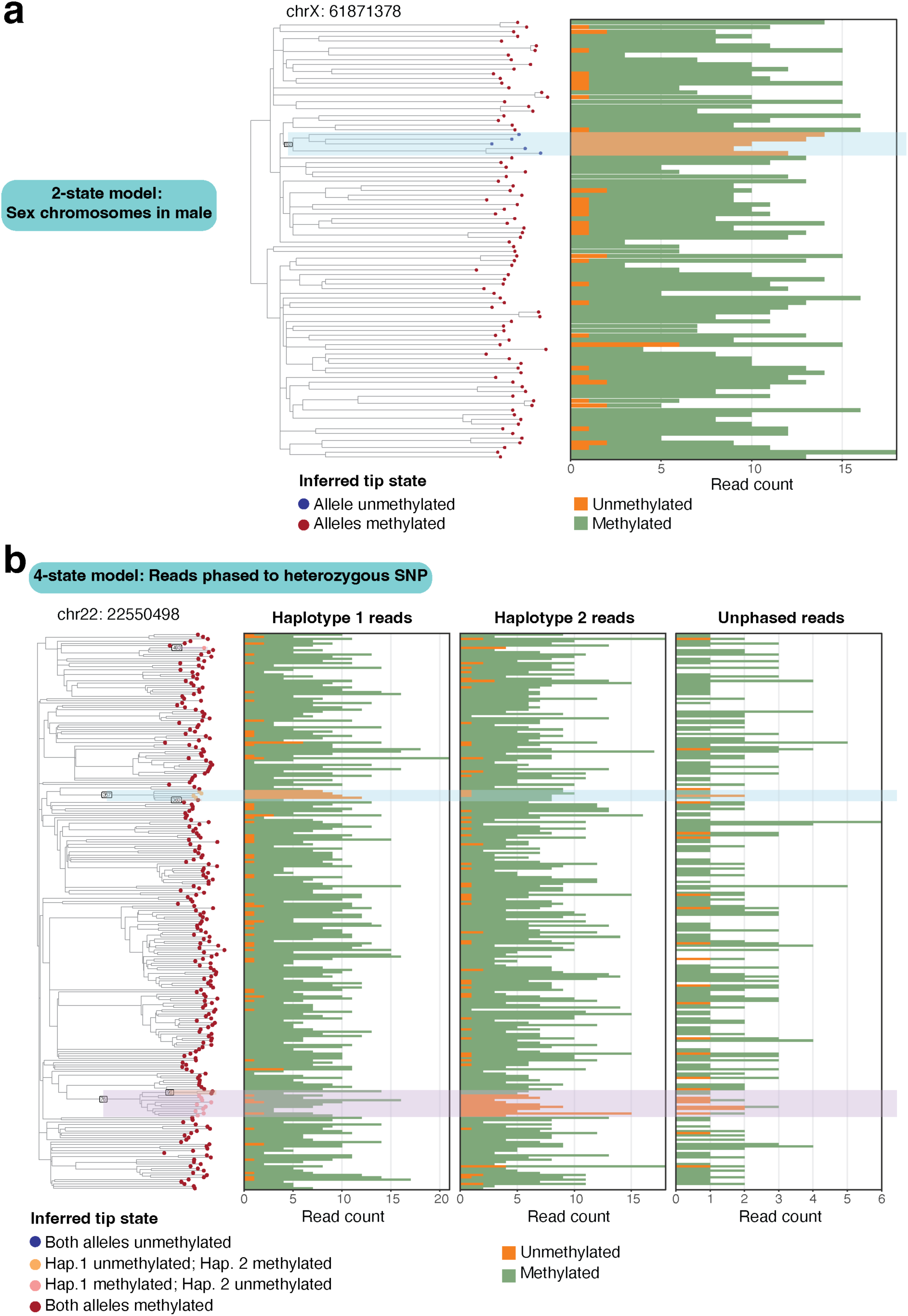
Two and four state version of Memento. **(a)** Example of Memento input and output data for the X chromosome in a male donor. The phylogenetic tree is shown on the left – the scale of the first 60 somatic mutations has been stretched to enable visualisation of the clonal structure established during foetal development. The observed counts of methylated and unmethylated reads for a given CpG on chromosome X are shown in the stacked barplot. The inferred methylation state for each colony is shown as a coloured dot on the tips of the phylogenetic tree. This example shows a loss in methylation in a clade towards the top of the panel (pale blue box). **(b)** Example of Memento input and output data for the 77-year-old female donor for a CpG near a heterozygous SNP on chromosome 22. The phylogenetic tree is shown on the left – the scale of the first 60 somatic mutations has been stretched to enable visualisation of the clonal structure established during foetal development. Stacked barplots show the observed counts of methylated and unmethylated base calls at that CpG for, in order, reads phased to haplotype 1, reads phased to haplotype 2 and reads that did not cross the SNP (unphased). The inferred methylation state for each colony is shown as a coloured dot on the tips of the phylogenetic tree. This example shows a heterozygous loss in methylation on haplotype 1 in a clade towards the top of the panel (pale blue box) and a heterozygous loss of methylation on the other haplotype towards the botton (lilac box).

**Extended Figure 3.**
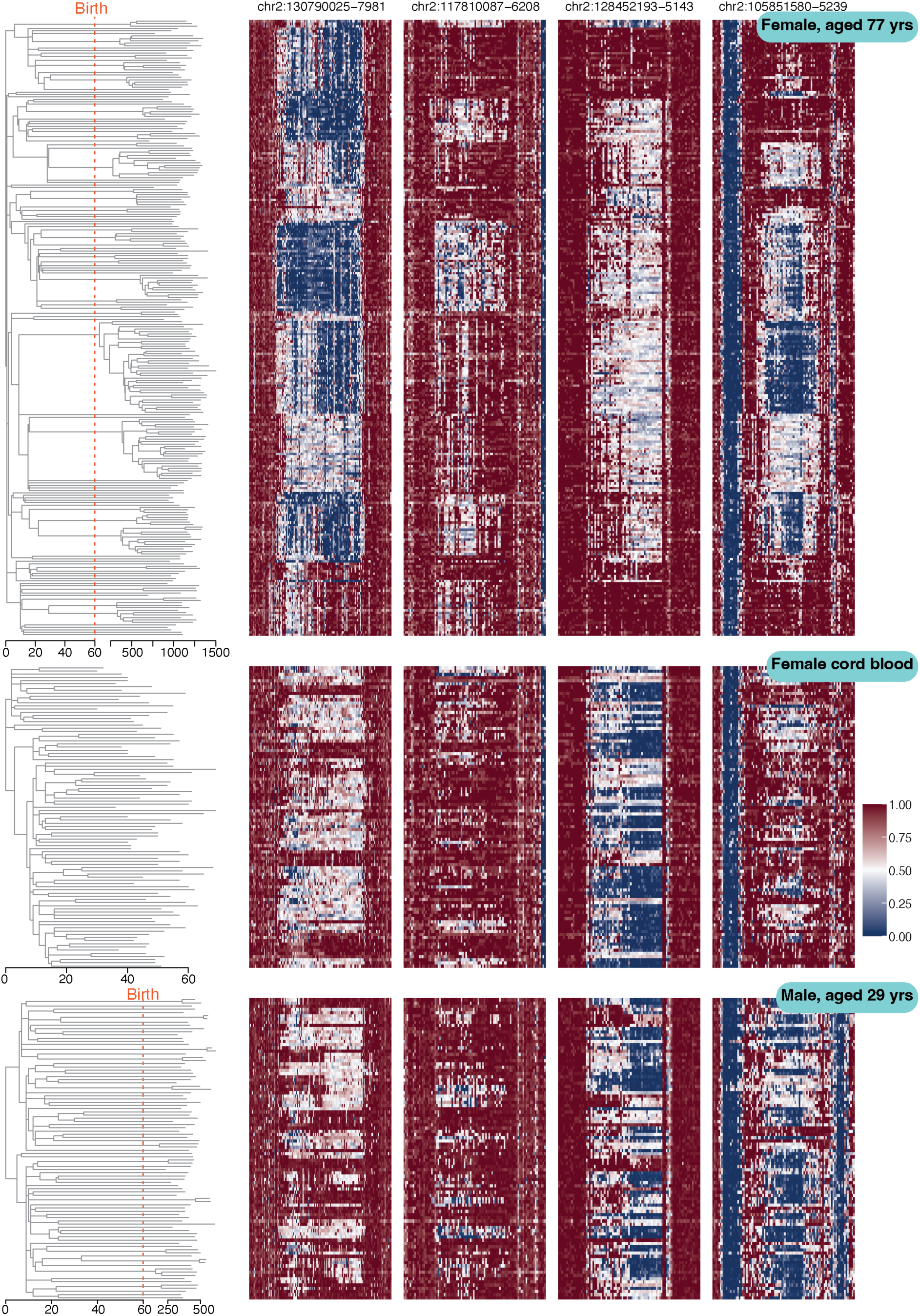
Examples of clustered methylation changes acquired during embryonic development. **(a)** Phylogenetic trees (left) alongside heatmaps showing colony-specific methylation profiles for four regions from chromosome 2 across three donors (a 77-year-old woman, a female neonate and a 29-year-old man). The phylogenetic tree shows the clonal relationships of each single-cell-derived colony, with branch lengths denoting the number of somatic mutations shared by all descendants of that lineage. For the adult donors, the axis for the first 60 mutations of molecular time has been stretched to enable visualisation of clonal structure generated during foetal development. Each tip of the phylogenetic tree represents an individual colony, and these are in line with each row of the heatmap. Each column of the heatmap represents a CpG within the region, in genomic order along the x axis, with the colour of each cell of the heatmaps showing the observed fraction of methylated reads at that CpG in that colony.

**Extended Figure 4.**
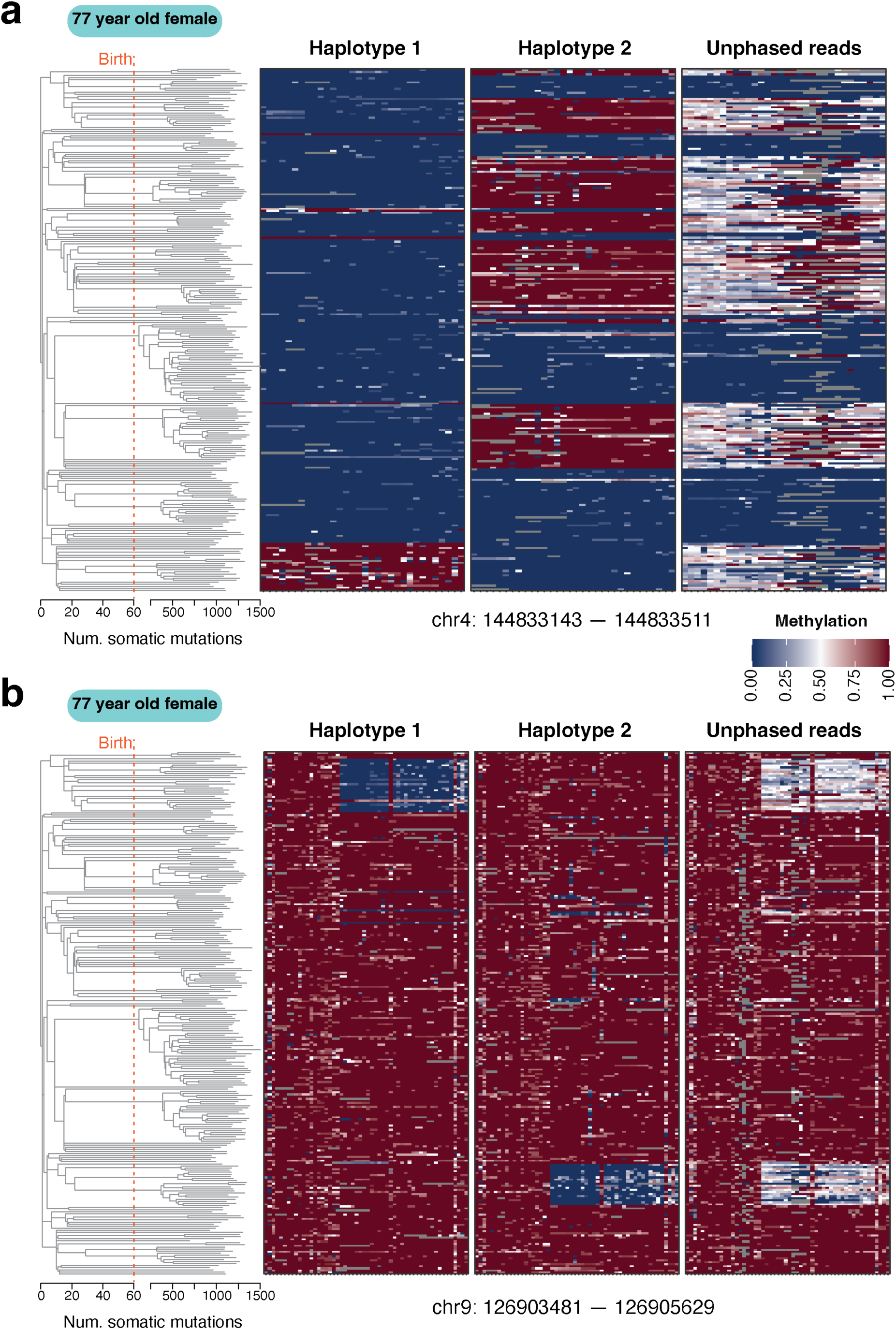
Allele-specific clusters of methylation change acquired during embryogenesis. **(a,b)** Two examples of methylation data for embryonic covarying regions phased to a nearby heterozygous SNP in the 77-year-old female donor on (**a**) chromosome 4 and (**b**) chromosome 9. In each, the phylogenetic tree is shown on the left – the scale of the first 60 somatic mutations has been stretched to enable visualisation of the clonal structure established during foetal development. Each tip of the phylogenetic tree represents an individual colony, and these are in line with each row of the heatmap. Each column of the heatmap represents a CpG within the region, in genomic order along the x axis, with the colour of each cell of the heatmaps showing the observed fraction of methylated reads at that CpG in that colony. The heatmaps depict, in order, reads phased to haplotype 1, reads phased to haplotype 2 and reads that did not cross the SNP (unphased).

**Extended Figure 5.**
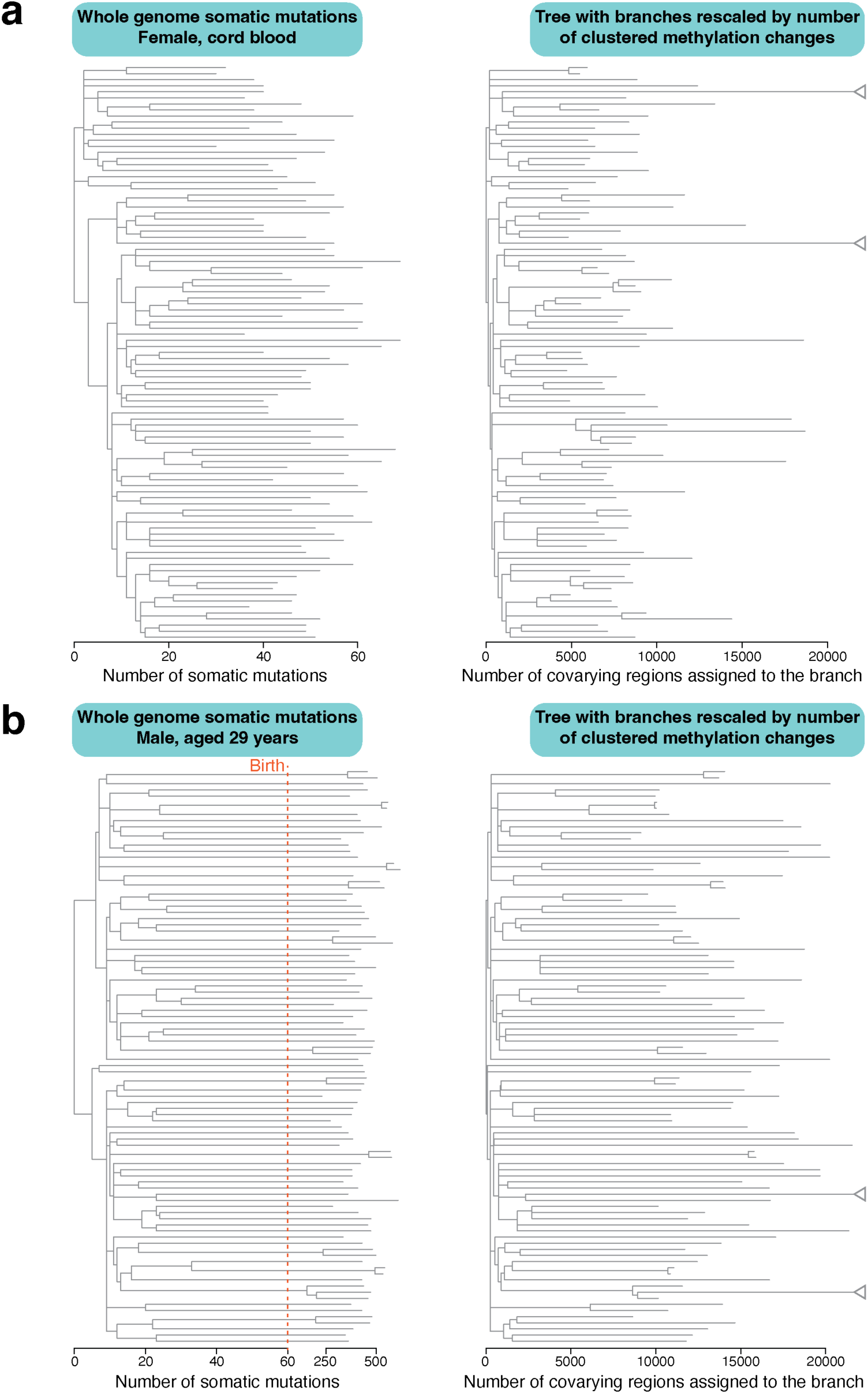
A period of rapid epigenetic change during embryonic development. **(a,b)** Comparison of trees with branch lengths scaled by number of somatic mutations versus clustered epigenetic changes for (**a**) a female cord blood donor and (**b**) a 29-year-old male donor. In each, the left panel shows the phylogenetic tree with branch lengths scaled by the number of somatic mutations, noting that the axis for the first 60 mutations of molecular time has been stretched in (**b**) to enable visualisation of clonal structure generated during foetal development. The tree on the right has the same branching structure, but branch lengths depict the number of separate regions with clustered methylation changes assigned to that lineage. This tree has had several branches truncated at 22,000 changes (triangles).

**Extended Figure 6.**
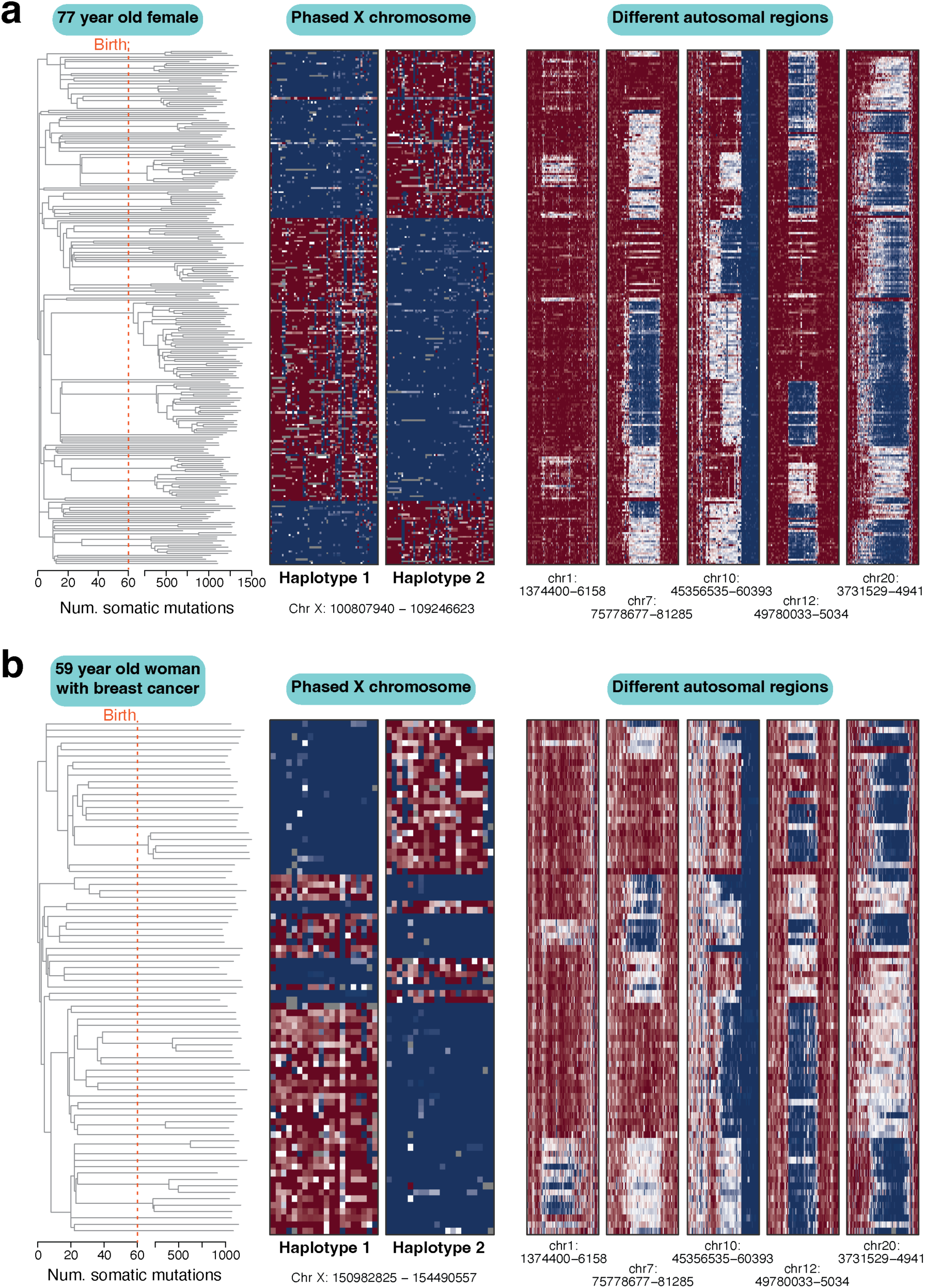
Methylation changes acquired during embryonic development occur after choice of X to inactivate. **(a,b)** Comparison of a region on the X chromosome with 5 regions from the autosomes in two female donors – (**a**) a 77-year-old female and (**b**) a 59-year-old woman with breast cancer. Phylogenetic trees (left) have had the axis for the first 60 mutations of molecular time stretched to enable visualisation of clonal structure generated during foetal development. Each donor has a heterozygous SNP within the chromosome X region, enabling methylation data to be phased to the two parental haplotypes, defining which parental copy has undergone X inactivation. Num., number; chr, chromosome.

**Extended Figure 7.**
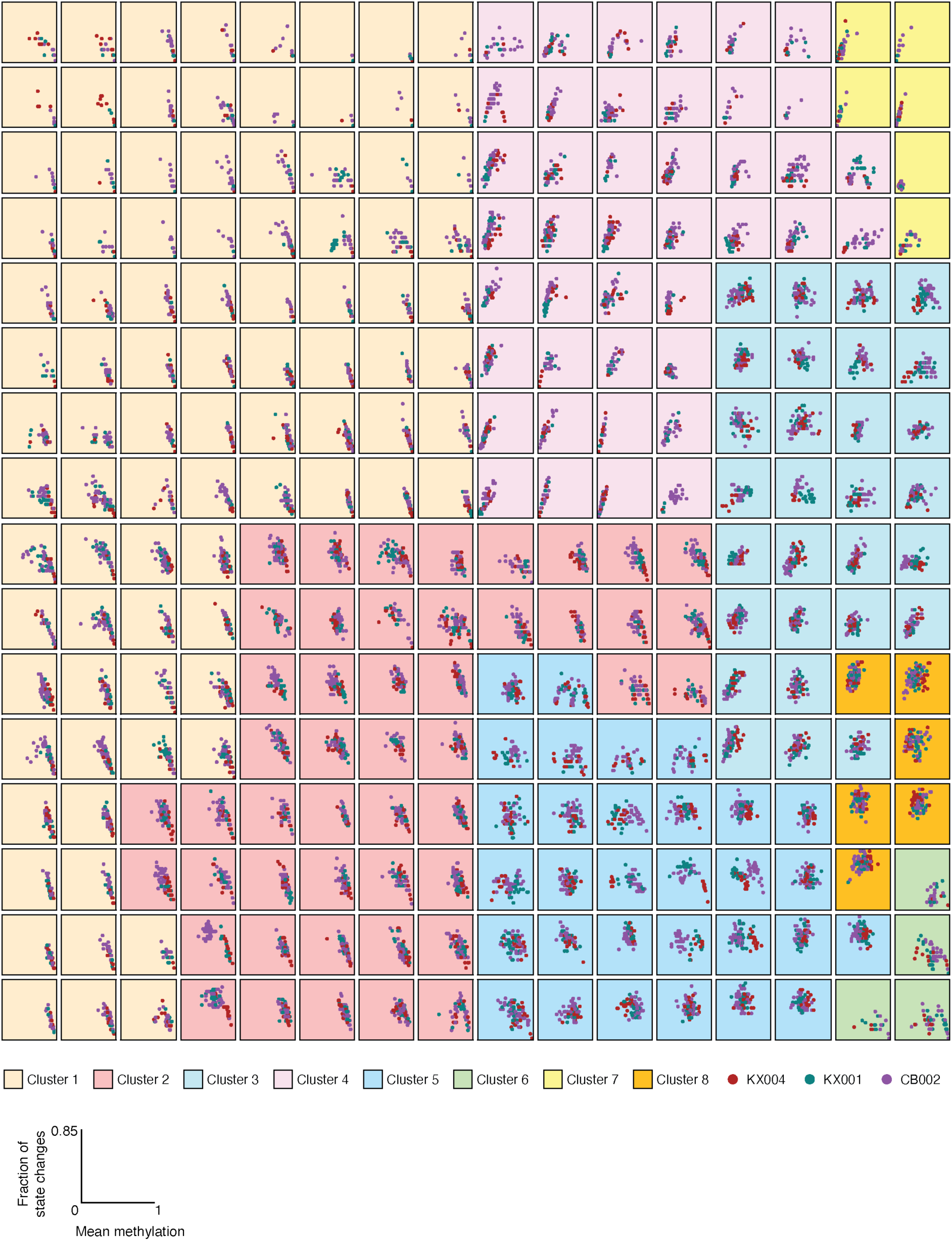
Clustering to identify distinct profiles of methylation change across 256 covarying regions. Each panel is a scatter plot for a specific genomic region containing 25-50 CpGs characterised by heterogeneity acquired during embryogenesis. Each point in a panel represents a specific branch of the embryonic tree, coloured according to the donor. The x axis shows the mean of the inferred fraction of methylation across the region’s CpGs for that branch, and the y axis shows the fraction of CpGs at which the inferred state changes from the state of the previous CpG. The background colour of the panels shows the cluster that region was assigned to and the panels are organised on the page along a Hilbert curve.

**Extended Figure 8.**
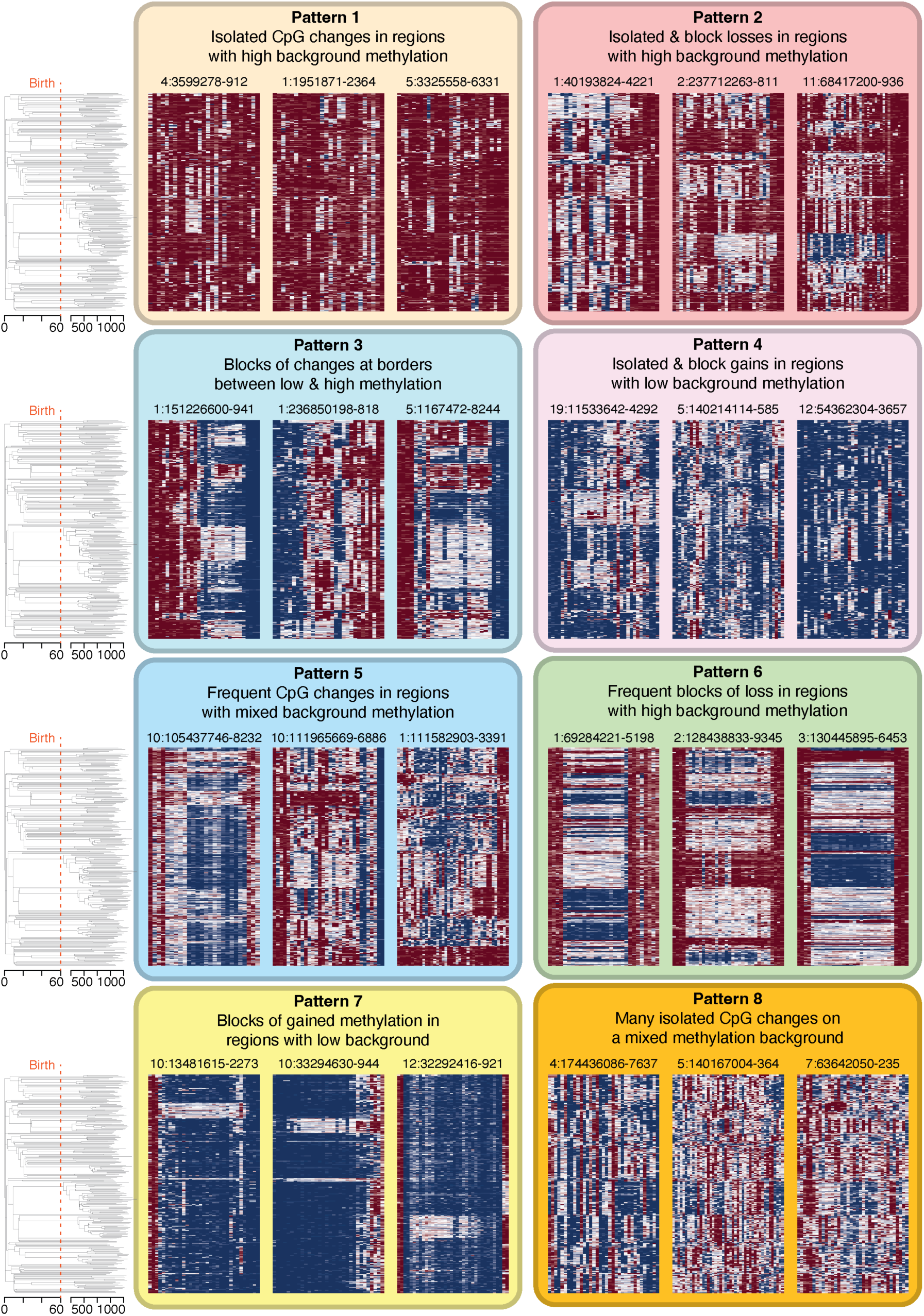
Distinct local profiles of methylation changes acquired during embryonic development. Hierarchical clustering of 3,129 genomic regions containing 25-50 CpGs by average methylation levels and frequency of methylation state changes revealed 8 major clusters. Representative examples for each pattern are distributed around the outside, showing heatmaps of colony-specific methylation for the 77-year-old female donor. Each row of the heatmap denotes the methylation state across the genomic region for a given colony, lined up with the tip of the phylogenetic tree representing that colony on the left of the figure.

**Extended Figure 9.**
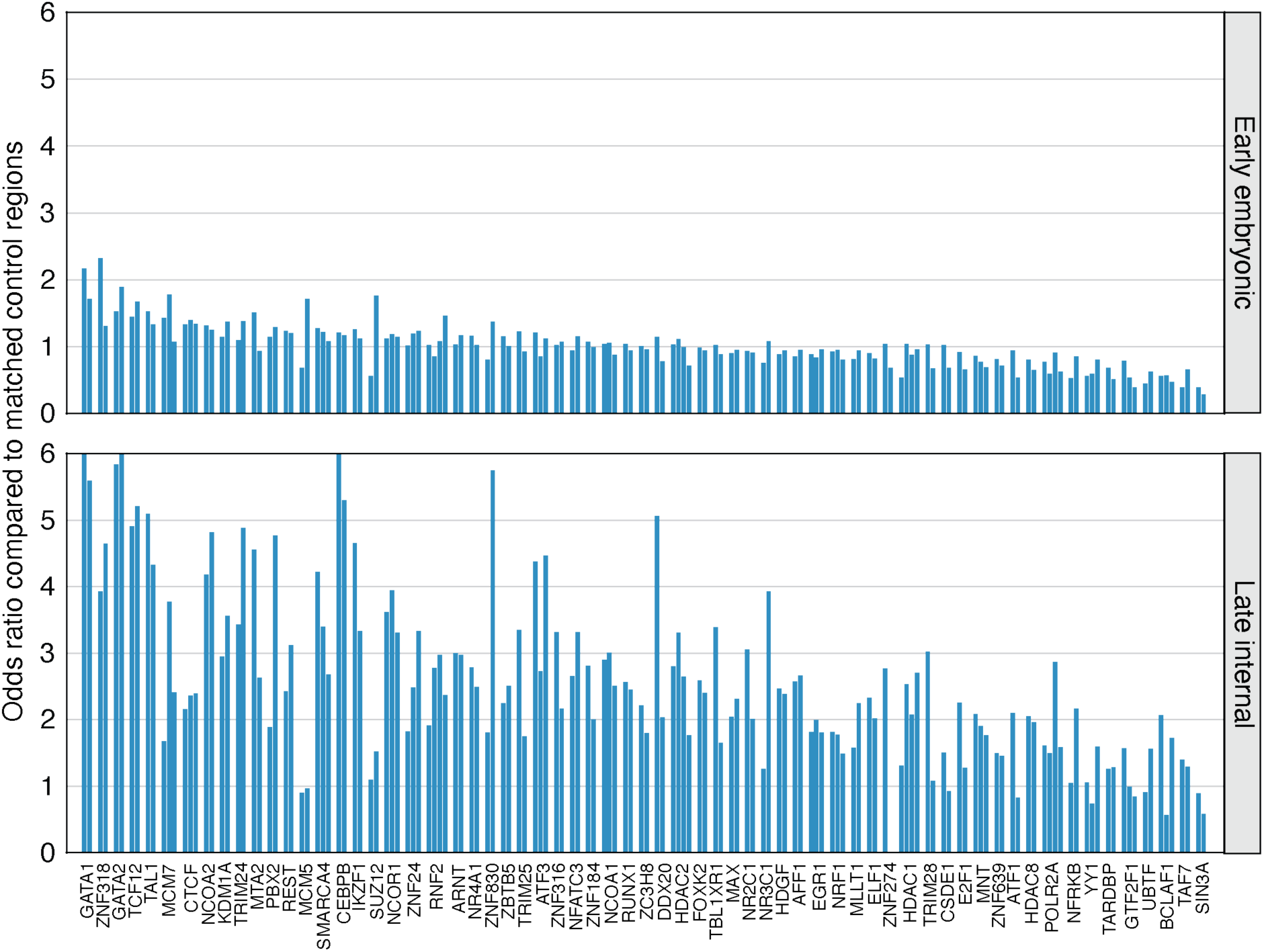
Correlation of regions showing heterogeneous methylation with transcription factor binding. **(a)** Barplots showing odds ratios (y axis) for enrichment of individual transcription factor binding (x axis) in regions acquiring clustered methylation changes in early embryogenesis (top) and late internal branches (bottom), compared to control regions matched for length and CpG density. The multiple bars within each transcription factor represent independent datasets from the K562 myeloid leukaemia cell line maintained in ENCODE.

**Extended Figure 10.**
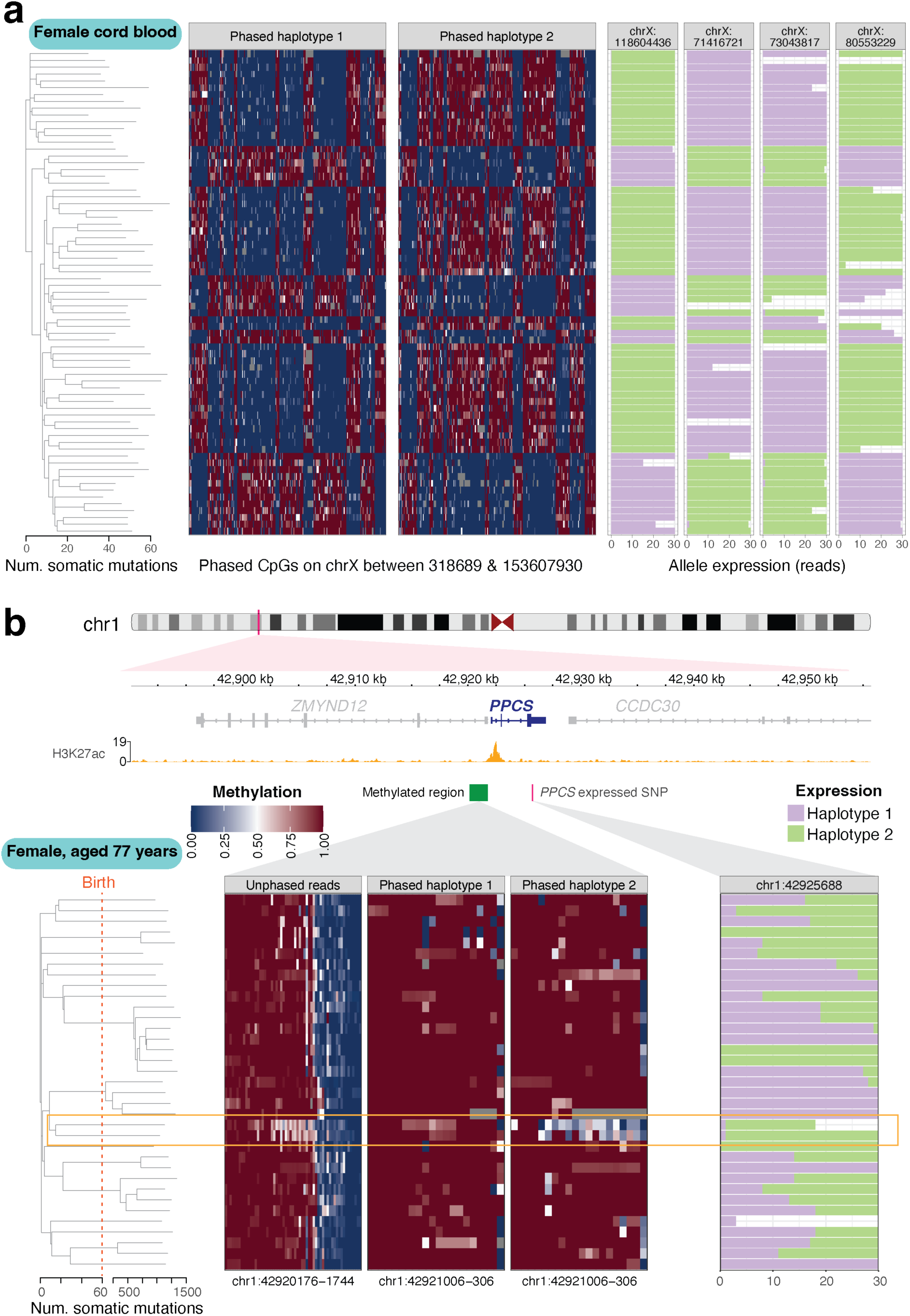
Transcriptional consequences of methylation changes acquired during embryonic development. **(a)** Methylation patterns on the X chromosome correlated with monoallelic expression of genes on the X chromosome in a female cord blood sample. The panels show, left to right, the phylogenetic tree, methylation heatmaps for a selection of phased CpGs along the whole of chromosome X, and allele-specific expression data for four expressed, heterozygous SNPs along the X chromosome. **(b)** Monoallelic expression of *PPCS* in the 77-year-old female donor. The top panel shows the region of chromosome 1 containing *PPCS*, including tracks for H3K27 acetylation (marking active enhancers). The bottom panels show, left to right, the phylogenetic tree, methylation heatmaps for an enhancer element containing eQTLs for *PPCS*, and allele-specific expression data for an expressed, heterozygous SNP in the gene. The donor has a heterozygous SNP within this enhancer region, enabling much of the methylation data to be phased to the two parental haplotypes. The orange box highlights an early embryonic clade that has acquired heterozygous methylation and shows monoallelic expression of *PPCS*.x

**Extended Figure 11.**
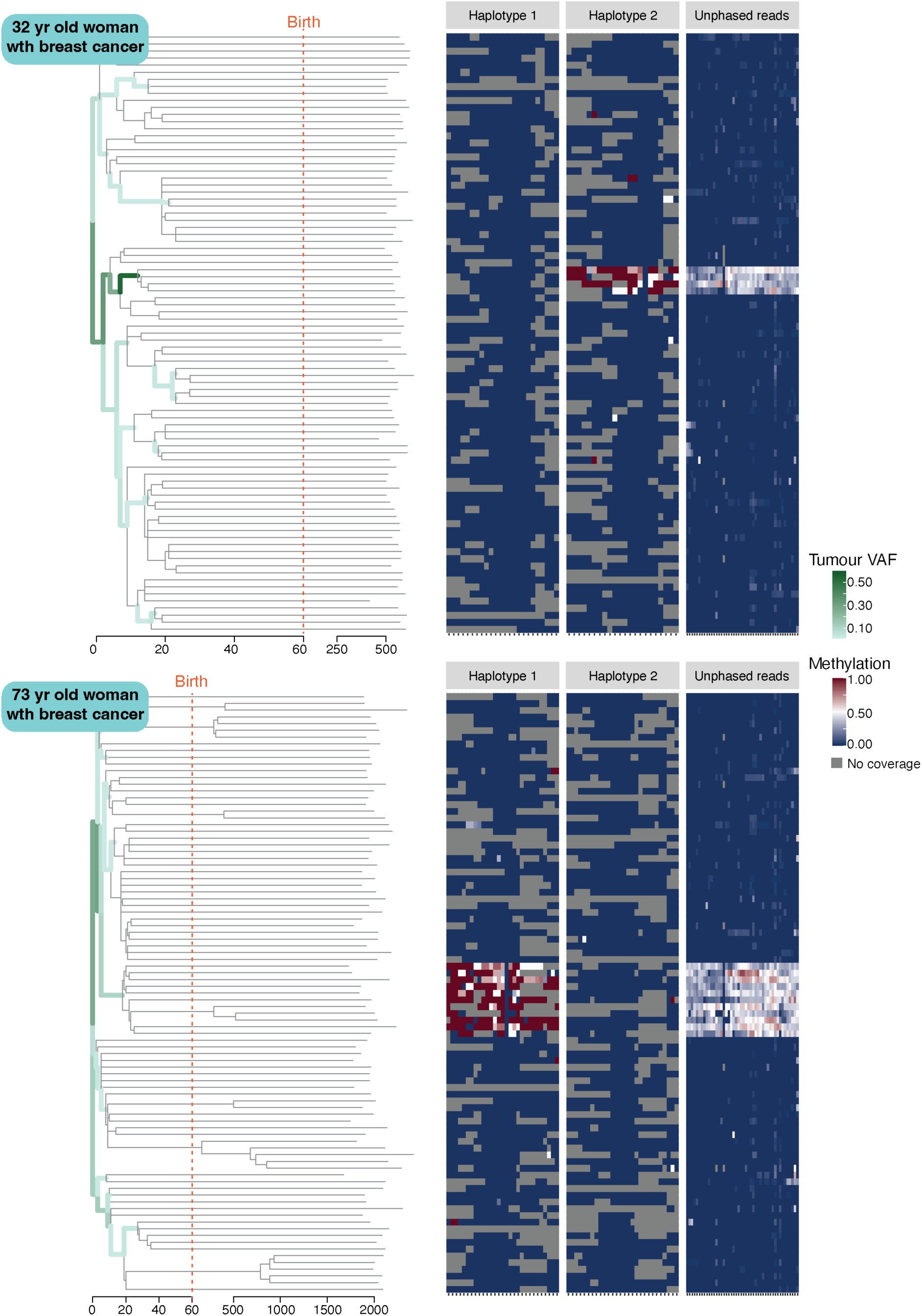
Allele-specific clusters of *BRCA1* promoter methylation acquired during embryogenesis. **(a,b)** Two examples of methylation data for *BRCA1* methylation phased to a nearby heterozygous SNP in (a) a 32-year-old woman with breast cancer and (**b**) a 73-year-old woman with breast cancer. In each, the phylogenetic tree is shown on the left – the scale of the first 60 somatic mutations has been stretched to enable visualisation of the clonal structure established during foetal development. Each tip of the phylogenetic tree represents an individual colony, and these are in line with each row of the heatmap. Each column of the heatmap represents a CpG within the region, in genomic order along the x axis, with the colour of each cell of the heatmaps showing the observed fraction of methylated reads at that CpG in that colony. The heatmaps depict, in order, reads phased to haplotype 1, reads phased to haplotype 2 and reads that did not cross the SNP (unphased). The colouring of early branches depicts the average variant allele fraction (VAF) of mutations assigned to that branch in the breast cancer from the same woman.

**Extended Figure 12.**
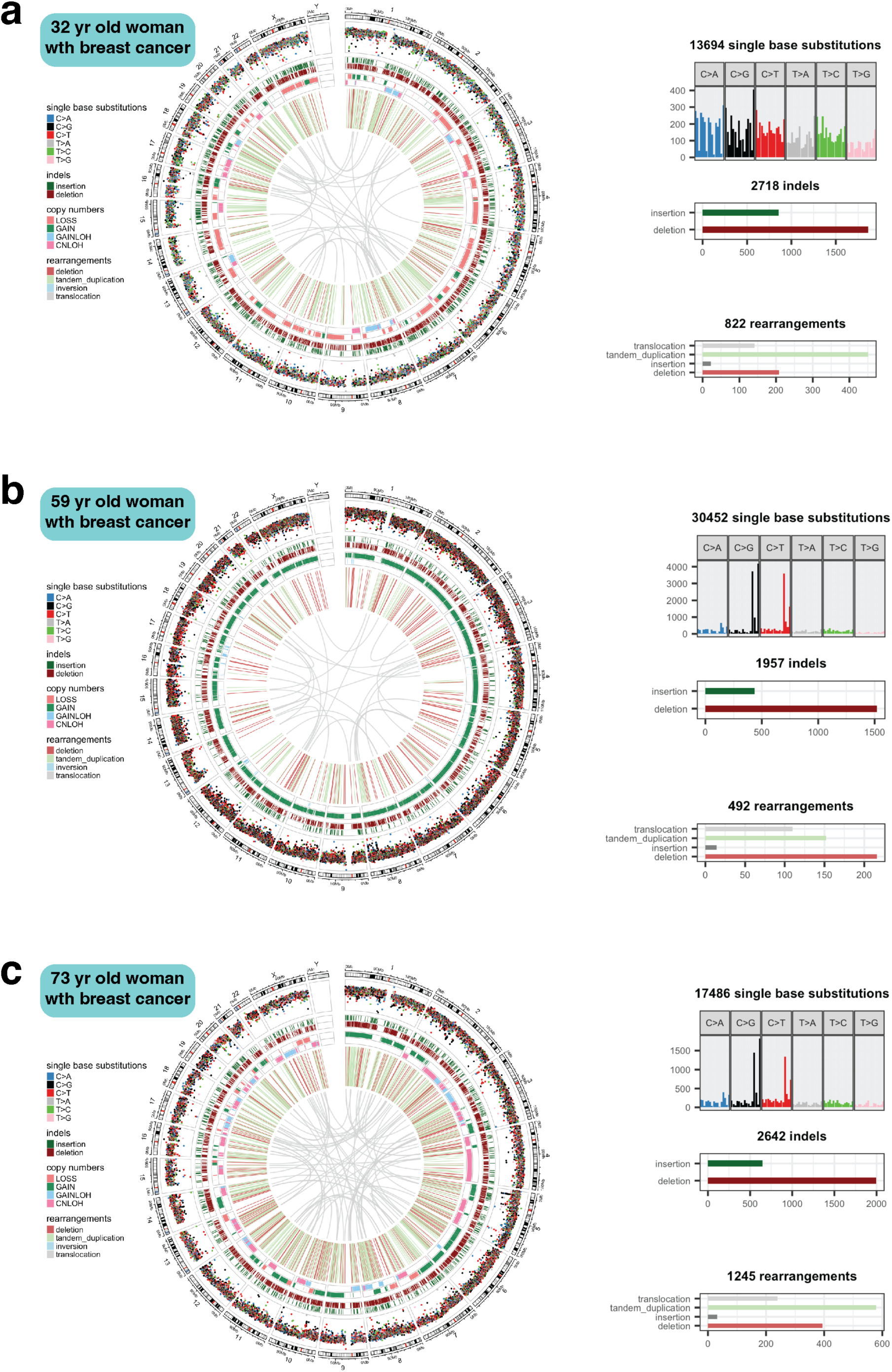
Somatic mutations in the breast cancers of three women with embryonic *BRCA1* promoter methylation. **(a-c)** Circos plots (left panels) and mutation types (right panels) for (**a**) a 32-year-old woman, (**b**) a 59-year-old woman and (**c**) a 73-year-old woman, each with breast cancer. The circos plots show, from outside to inside in order – chromosome ideograms; scatter plots of somatic base substitutions with genomic position on x axis and log distance from previous mutation on y axis, coloured by mutation class; locations of small insertions; locations of small deletions; regions showing copy number loss or gain; regions showing loss-of-heterozygosity; within-chrosome structural variants, coloured by type; interchromosomal structural variants. The right panels show, from top to bottom in order – the mutational spectrum of base substitutions; numbers of small indels and distribution of types of structural variants.

